# Cryo-EM and cryo-ET reveal organelle-scale spiral filaments of a malaria parasite dynamin-related protein for membrane fission

**DOI:** 10.64898/2026.12.08.766550

**Authors:** Amanda A. Riccio, Abdur Rahman, Jonathan Bouvette, MacKenzie Cassity, Erik Zupa, Venu Gopal Vandavasi, Philip Mwendwa, John R. Jimah

## Abstract

Dynamin-related proteins (Drps) catalyze membrane fission in key processes including endocytosis and organelle division, acting at sites ranging from narrow necks of endocytic vesicles to large multi-membrane organelles. However, the structural principles governing how Drps assemble large-diameter filaments for organelle fission remain unknown. Here, we show the malaria parasite Drp, PfDyn2, forms large spiral filaments and is sufficient for fission. A cryo-electron microscopy structure identifies oligomerization interfaces, and comparative analysis suggests that repositioning of α-helices is associated with increased diameter. Cryo-electron tomography reveals spiral filaments in a rung-offset organization with diameters comparable to target organelles, with implications for membrane constriction and fission. Together, these findings provide structural insight into how Drps assemble spiral filaments of distinct diameters for fission across membrane substrates of different scales.

## Introduction

Membrane fission is fundamental to cellular life and is central to processes including organelle division, endocytosis, and membrane trafficking. Membranes that undergo fission span a broad range of sizes and topologies, from narrow vesicle necks to large multiple-membrane organelles. Dynamin-related proteins (Drps) are a superfamily of fission proteins that function across this diversity of membrane substrates.

Drps are large GTPases that catalyze membrane fission by assembling into spiral filaments that encompass and constrict a membrane substrate upon GTP binding and hydrolysis. In addition to a conserved GTPase domain, Drps contain an α-helical stalk domain that mediates oligomerization, some membrane fission Drps have specialized domains for lipid interaction, protein-interaction, and an α-helical bundle signaling element (BSE) that transmits conformational changes upon GTP hydrolysis. A unifying theme across membrane fission Drps is that they form cylindrical scaffolds that can encompass a membrane substrate, constrict and catalyze fission of the underlying membrane. In solution, early electron microscopy describe ∼50 nm diameter spirals for human dynamin 1 (HsDyn1), a size consistent with necks of budding endocytic vesicles(*1*, *2*), whereas wider assemblies of ∼100 nm(*3–5*) have been described for mitochondrial fission Drps (HsDrp1 and yeast Dnm1), consistent with mitochondrial constriction sites, yet atomic models of organelle-scale Drp spiral filaments are lacking(*6*). In turn, there is a limited understanding of structural principles that specify filament diameter and curvature. The structural rules that specify how Drps organize into polymers with distinct spiral geometry, and how this geometry facilitates fission of large-diameter organelle-scale substrates, remains an open question.

The malaria parasite *Plasmodium falciparum* encodes a dynamin-related protein, PfDyn2, implicated in division of both the mitochondrion and the apicoplast, a quadruple membrane plastid. Because these organelles cannot be generated *de novo*, their division is essential for parasite propagation. PfDyn2 therefore provides an opportunity to examine how a Drp assembles into a spiral filament scaffold compatible with organelle-scale fission.

Here, we combine cryo-electron microscopy (cryo-EM) and cryo-electron tomography (cryo-ET), biochemical reconstitution, and parasite cell biology to define PfDyn2 assembly and membrane fission activity, providing a structural mechanism for how Drps form large-diameter spiral filaments to catalyze membrane fission.

## Results

### Single particle Cryo-EM structure of PfDyn2 spiral filament

To define the molecular basis of organelle fission Drps assembly and function, we purified full-length PfDyn2 (Fig. 1A, fig. S1A). PfDyn2 assembled as a higher-order oligomer on size-exclusion chromatography (SEC). Analytical ultracentrifugation (AUC) independently confirmed the assembly into higher-order species (fig. S1B-C). Cryo-electron microscopy (cryo-EM) and negative stain electron microscopy (EM) micrographs revealed filamentous spiral structures (Fig. 1B, fig. S2A). We determined the 4.25 Å cryo-EM structure of PfDyn2 decamer, with local resolution ranging from 3.4 Å to 9 Å (Fig. 1C-E, and Fig. S2). The decamer is a segment of the larger, extended PfDyn2 homo-oligomeric spiral filament structure visible on the cryo-EM micrographs. The inner core of the filament contains most of the high-resolution information, while the distal globular region appeared to be highly mobile and exhibited lower resolution (Fig. 1C-E and fig. S2D). To address the resolution disparity, we performed masking on a monomer and local refinement in this region. This approach enhanced the resolution of the distal region from a local resolution of ∼3.5 Å to 9 Å to approximately ∼2.1 Å to 7.8 Å (fig. S2F-I). We identified the majority of the amino acid sequence within the experimental density (fig. S3-4). However, residues 505 to 605 are not visible in the cryo-EM single particle density, likely owing to a predicted long flexible region, as determined by DISOPRED(*7*, *8*) (fig. S3B) and AlphaFold predictions(*9*). The structure revealed domains characteristic of membrane fission Drps: (1) a GTPase domain, or G-domain, residues 29-299; (2) a bundle signaling element (BSE), a defined motif composed of three α-helices, which are non-contiguous at the amino acid sequence level, comprising residues 1-28, 300-328, 678-709; and (3) a stalk domain (residues 329-520, and 610-678) (Fig. 1 and figs. S3-4).

**Fig. 1.**
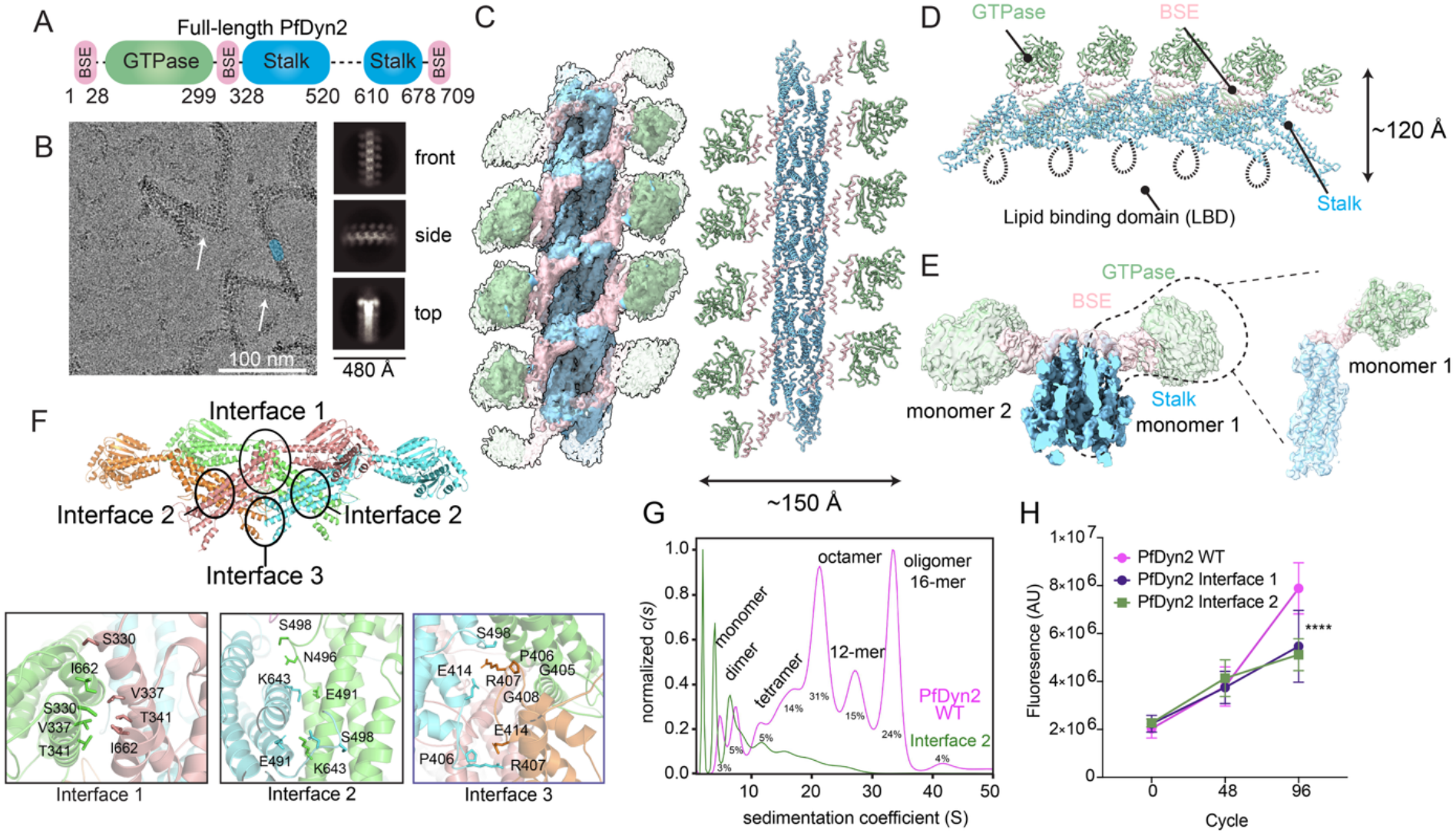
Cryo-EM structure of PfDyn2 and analysis of PfDyn2 homo-oligomer filament interfaces. **A.** Domain schematic: GTPase domain (green), Bundle signaling element (BSE) (pink), and Stalk domain (blue). **B.** Cryo-EM micrograph and 2D class averages. Arrows indicate spirals, blue line indicates a decameric portion of the Drp filament **C.** Front view: Filament cryo-EM map (transparent) locally filtered (colored), (right) oligomer of atomic model. **D.** Side view of oligomeric atomic model. **E.** Slice through top view of filament cryo-EM map **F.** Interfaces 1, 2, and 3. Zoom-ins of the interfaces. **G.** AUC of PfDyn2 WT (pink) and PfDyn2 Interface 2 mutation (hunter green line). PfDyn2 WT AUC data is also displayed in Fig. 1SC. Relative proportion of each oligomeric species of PfDyn2 WT, shown as a percentage of the total AUC area. **H.** Parasite growth was measured using a Hoechst-based fluorescence assay over two asexual life cycles (96 hours) WT (pink), Interface 1 (purple), Interface 2 (green). Mean fluorescence displayed and error bars are standard deviation. Asterisks are p<0.0001.

### Identification of three oligomeric interfaces

To provide insight into the structural basis of PfDyn2 filament formation, using PDBePISA analysis(*10*, *11*) and a structure-guided approach, we identified three oligomeric interfaces within the stalk domains and generated mutants that disrupt the stability of the interfaces: S330R/V337R/T341R/I662R (interface 1 mutant), E491A/N496A/S498A/K643A (interface 2 mutant), and G405A/P406A/R407A/G408A (interface 3 mutant) (Fig. 1F and fig. S5A-C). PfDyn2 WT had a distribution profile of approximately 3 % monomer, 5 % dimer, 5 % tetramer, 31 % octamer, 15% 12-mer and 24 % 16-mer oligomer, as determined by AUC (Fig. 1G and fig. S1C). Consistent with a disruption of an oligomeric interface, mutations at interfaces 1, 2, and 3 resulted in mutant PfDyn2 organizing as low-order oligomers (Fig. 1G, WT and Interface 2 mutant; and fig. S5D (Interfaces 1, 2, and 3 mutants)). In particular, mutations at interface 1 shifts the oligomeric population to nearly all octamer, while interface 2 mutant nearly 100% is contained in the monomer or dimer peaks. Negative stain EM observations support the populations measured in AUC (fig. S5E)

To determine the importance of the PfDyn2 oligomerization interfaces *in vivo*, we generated a parasite line ectopically expressing GFP-tagged PfDyn2WT (PfDyn2-GFP WT), which grew comparably to the parental 3D7 strain (fig. S6A-C). Consistent with previous reports, PfDyn2-GFP WT localized in puncta at the apicoplast and the mitochondria during the schizont stage (fig. S6D-E)(*12*, *13*). We then generated parasite lines expressing PfDyn2-GFP oligomerization interface mutants. Because interface 2 forms the core stalk-stalk dimer and interfaces 1 and 3 contribute to higher-order oligomerization, we prioritized mutations to interfaces 1 and 2 as representative core-assembly and higher-order interfaces, respectively (fig. S6F). Parasites expressing interface 1 or interface 2 mutants showed significant growth defects after two growth cycles (Fig. 1H). Thus, our data highlight that PfDyn2 oligomerization interfaces are critical for filament assembly *in vitro* and for parasite viability.

### PfDyn2 exhibits Drp-like GTPase activity

Our structural analyses revealed a GTPase domain characteristic of Drps. We therefore sought to characterize the kinetic properties of this GTPase. While PfDyn2 was previously shown to be an active GTPase(*12*), its enzyme kinetic properties (*k*_cat_ and *K*_m_) were unknown. In the presence of 150 mM KCl, which mimics physiological conditions(*14*), these kinetic parameters for the GTP hydrolysis reaction were *k*_cat_= 2.7 ± 0.3 min^-1^ and *K*_m_= 428 ± 111 μM (Fig. 2A). PfDyn2 WT had basal GTPase activity comparable to previously published GTPase activity for HsDrp1(*15*, *16*) and HsDyn1(*17*, *18*).

**Fig. 2.**
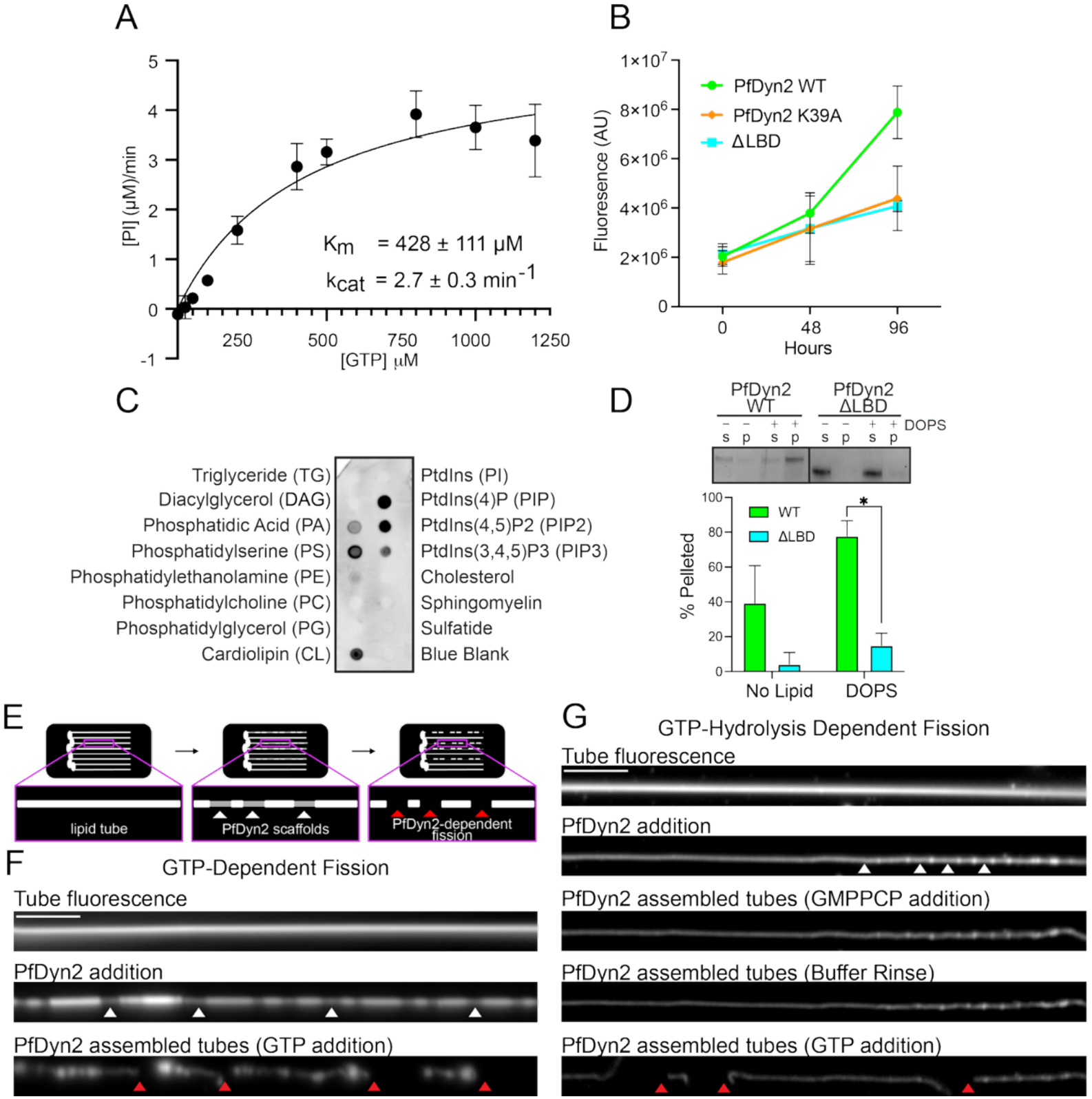
PfDyn2 is a membrane fission Drp. **A.** PfDyn2 WT GTPase kinetics. **B.** Parasite growth using a Hoechst-based fluorescence assay over two asexual life cycles (96 hours), PfDyn2 WT (green), Δ lipid binding domain (LBD) (cyan) and K39A (orange). Mean fluorescence displayed and error bars are standard deviation. P-values: K39A p=0.03 and Δ LBD p<0.0001 at 96 hours. **C.** Protein-lipid overlay (PLO) assay. **D.** Top, Representative SDS-PAGE gel; Bottom, quantification of a sedimentation assay for PfDyn2 WT and Δ LBD in the pellet (P) or supernatant (S) fraction in the presence or absence of liposomes (DOPS). Gel contrasted for clarity. **E.** Schematic of supported membrane tubes (SMrTs) assay. **F-G.** (SMrTs) assay of PfDyn2:GTP **(F)** or GMPPCP followed by GTP **(G)**. White arrowheads highlight regions of protein-lipid scaffolds. Red arrowheads mark sites of scission. Scale bars = 5 µm. Image contrast enhanced for clarity.

In *bona fide* membrane fission Drps, mutations of a conserved lysine to alanine in the GTPase domain removes a positive charge that stabilizes the β- and γ-phosphates(*19*) and renders dynamin defective in GTP binding and hydrolysis. Sequence alignments of PfDyn2, HsDrp1, and HsDyns (dynamin 1 and dynamin 3) identified PfDyn2 K39 as the corresponding conserved residue in the P-loop (fig. S7A-B). Consistent with an essential catalytic role, PfDyn2 K39A showed no measurable *in vitro* GTPase activity under the conditions tested (fig. S7C). To investigate if the GTPase activity is required for PfDyn2 function *in vivo*, parasites expressing PfDyn2 K39A showed significant growth defects after two growth cycles (Fig. 2B). Together, these data demonstrate that PfDyn2 is an active membrane fission Drp GTPase *in vitro* and that this GTPase activity drives Drp function and parasite fitness *in vivo*.

### PfDyn2 binds negatively charged membrane lipids via an uncharacterized lipid binding domain

One mechanism by which peripheral membrane proteins are recruited to a target membrane is through direct interaction with specific membrane lipids. A protein-lipid overlay (PLO) assay (Echelon Biosciences) revealed PfDyn2 bound several anionic lipids (Fig. 2C and fig. S8A), notably, including lipids found in the apicoplast and mitochondrial membranes(*20–22*). These interactions were also visualized via cryo-EM with PfDyn2 spirals decorating liposomes (fig. S8B). Peripheral membrane proteins with these lipid binding profiles often have a Pleckstrin homology (PH) domain (e.g. HsDyns), a BAR domain (e.g. amphiphysin), Drp-targeting determinant (DTD) (e.g. Drp6), or variable disordered domain (e.g. Drp1), among other lipid binding domains(*23*, *24*). After examining the cryo-EM structure of the PfDyn2 filament, the AlphaFold predicted structure, electrostatic potential mapping (fig. S8C), and additional DisoLipPred(*25*) analyses, we hypothesized that the lipid binding residues would be mainly attributed to the unstructured loop that juts out of the stalk domain and is absent in the cryo-EM structure. We generated a deletion construct of this lipid binding domain (LBD) (Δ495-605), PfDyn2 ΔLBD (Fig. S8C). PfDyn2 ΔLBD showed negligible binding to membrane lipids in a protein-lipid overlay assay (fig. S8D).

To confirm the membrane binding properties of PfDyn2, we analyzed lipid binding interactions using liposome cosedimentation assays (Fig. 2D and fig. S8E-F). Consistent with PfDyn2 interaction with liposomes, in the presence of 1,2-dioleoyl-*sn*-glycero-3-(phospho-L-serine) (DOPS), a biochemical substitute for naturally occurring PS, PfDyn2 WT accumulated in the pellet (Fig. 2D). In contrast, PfDyn2 ΔLBD minimally accumulated in the pellet in the presence of liposomes, (Fig. 2D), consistent with the loss of lipid binding observed by the protein-lipid overlay assay. A liposome mixture (20% DOPS/50% 1,2-dioleoyl-*sn*-glycero-3-phosphocholine (DOPC)/30% 1,2-dioleoyl-sn-glycero-3-phosphoethanolamine (DOPE), approximating the apicoplast(*20*), equally pelleted PfDyn2 WT (fig. S8E-F). Unlike HsDyn1, which has liposome-stimulated GTPase activity via GTPase domain dimerization across filament rungs(*26*), PfDyn2 WT showed no lipid-dependent stimulation, consistent with loose spiral filaments lacking GTPase domain contacts (fig. S8B). GTPase activity was similar between PfDyn2 WT and PfDyn2 ΔLBD, indicating intact folding and catalysis of the PfDyn2 ΔLBD mutant but loss of lipid binding (fig. S8G).

Parasites expressing PfDyn2-ΔLBD showed reduced parasite fitness (Fig. 2B), likely due to disrupted membrane targeting to the apicoplast and mitochondrion and interference with endogenous PfDyn2 assemblies. Together, we find that PfDyn2 binds membrane lipids characteristic of target organelle membranes and identify an LBD critical for parasite fitness.

### PfDyn2 is a GTP-dependent membrane fission protein

To determine if PfDyn2 is sufficient to catalyze membrane fission, we performed a supported membrane tubulation (SMrT) assay(*27*, *28*), motivated by its lipid interactions, *in vitro* GTPase activity, and structural similarity to Drps. PfDyn2 addition onto fluorescent lipid tube scaffolds led to nucleation and assembly (Fig. 2E-F, movies S1-3). While, in the absence of nucleotide, no fission events were detected, GTP addition generated fission events (Fig. 2E-F, fig. S9, and movies S1-3).

To further investigate if observed membrane fission events required GTP hydrolysis, we examined tube fission in the presence of the non-hydrolysable GTP analogue, GMPPCP. Once again, PfDyn2 addition onto fluorescent lipid tube scaffolds led to nucleation and assembly (Fig. 2G and movies S4-6). However, the addition of GMPPCP to the PfDyn2 assemblies on lipids did not lead to visible fission events, as predicted if membrane fission were GTP hydrolysis-dependent. Subsequent removal of GMPPCP, by washing the PfDyn2-bound lipid tubes with buffer, followed by the addition of GTP, generated fission events (Fig. 2G and fig. S9) demonstrating reversibility of a nucleotide analogue binding and GTP-dependent hydrolysis.

### Cryo-ET reconstructions of PfDyn2 show organelle-scale diameter and rung-offset organization

Our cryo-EM analysis resolved only a rigid, portion of the PfDyn2 spiral filament visible by cryo-EM and negative stain EM (Fig. 1B and fig. S2A). To assess the assembly and geometry, we subjected the PfDyn2 spiral filaments to cryo-ET (Fig. 3A, movies S7-13). The segmented PfDyn2 spiral filaments appeared to be highly heterogeneous in diameter and inter-rung distance (Fig. 3A-C, fig. S10-11 and movies 7-16). To quantify the organization of the spiral filaments, we analyzed 10 well-reconstructed spiral filaments (fig. S10). Across these reconstructions, PfDyn2 spirals had an average outer diameter of 104.5 ± 12.0 nm, inter-rung distance of 48.4 ± 8.7 nm, and an inner luminal diameter 38.7 ± 3.7 nm (Fig. 3C).

**Fig. 3.**
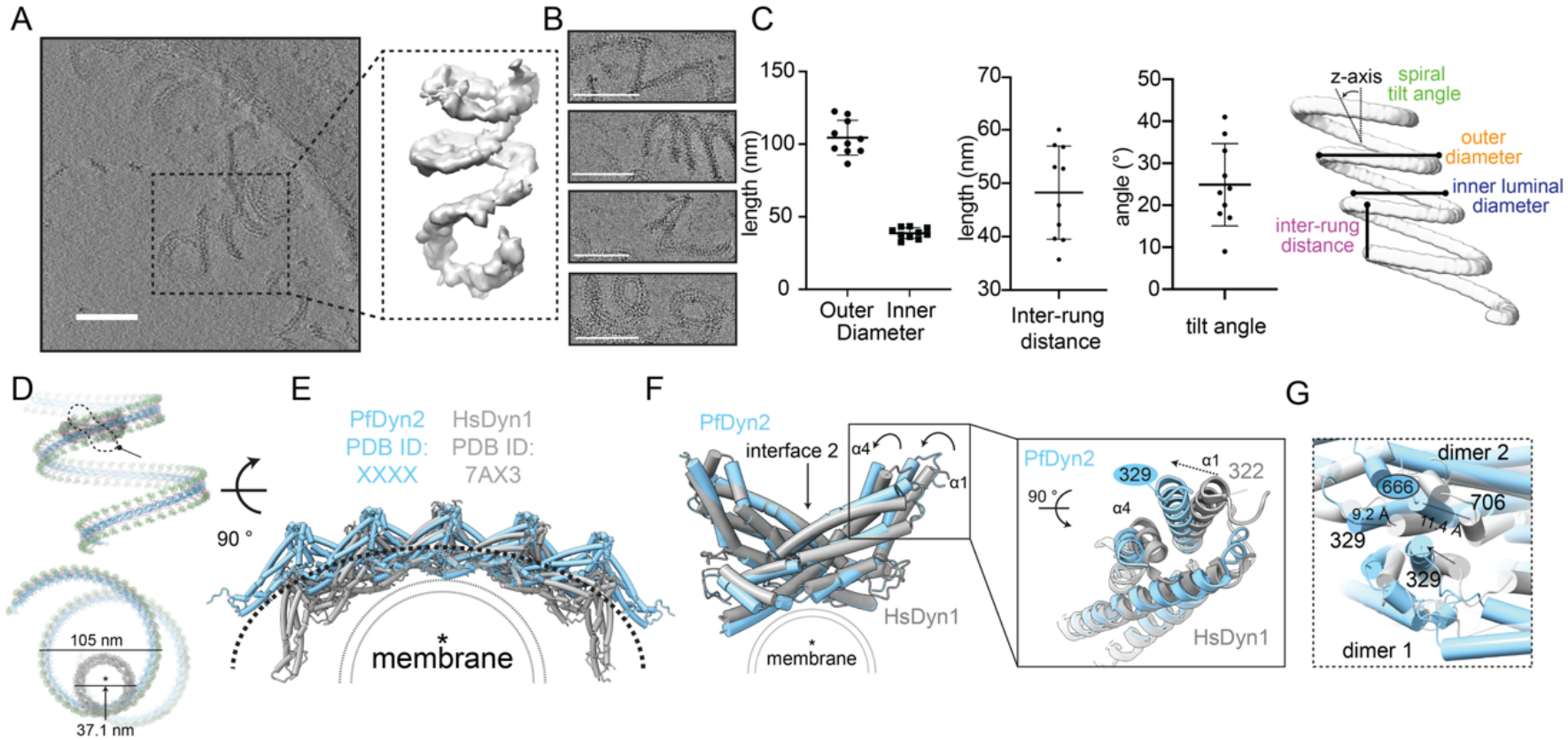
Cryo-ET and Cryo-EM of Drp filament curvatures. **A.** A Cryo-ET slice with a zoom-in inset (right) of a 3D segmented Drp spiral. **B.** Sample cryo-EM micrographs of spiral heterogeneity. **A-B.** Scale bar = 100 nm. **C.** (left) outer and inner luminal diameters of the spiral filaments, (middle) spiral filament geometric parameters of inter-rung distance and tilt angle, (right) 3D projection of an averaged spiral displaying a schematic of spiral diameter and geometric parameters. **D.** Fit and extension of repeating units into an average spiral density (Fig. S12 and colored by domain, Fig. 1A) compared to HsDyn1 PDB ID: 7AX3 (gray). **E.** Atomic model of PfDyn2 compared to decamer PDB ID: 7AX3 aligned through interface 2. Dotted line indicates filament curvature of PfDyn2. **F.** Stalk domains of PfDyn2 (blue) and HsDyn1 (gray) interface 2 aligned. (Inset) zoom-in on α1-α4. **G.** A zoom-in on a tetramer unit of PfDyn2 (blue) and HsDyn1 (gray).

Unexpectedly, PfDyn2 spiral filaments adopt a rung-offset organization in which successive rungs are laterally displaced rather than perfectly stacked (Fig. 3C-D and fig. S10-12). Tilt angles, defined as the angle between the spiral filament centerline and the Cartesian z-axis, of PfDyn2 filaments ranged from ∼10 to 40°, (μ= 25 ± 9.8°) (Fig. 3C). Consistent with the rung-offset assembly, cross-sections perpendicular to the spiral centerline were elliptical, with an inner luminal diameter 34.7 nm ± 13.4 nm in the minor axis and 38.7 ± 3.7 nm in the major axis. To visualize how the cryo-EM-derived decamer segment would extend into a PfDyn2 spiral filament, we docked in translated copies of our decamer molecular structure (Fig. 1) into a volume generated from averaging the geometric parameters of the segmented tilt series (Fig. 3C-D and fig. S10-11). Tomographic reconstructions allowed us to probe the architecture of individual spiral filaments (fig. S10 and movies S14-16). Cryo-ET therefore reveals a spiral filament organization with both organelle-scale diameter and rung-offset organization, features that may be relevant to how Drps encircle and constrict organelle-scale substrates.

### Stalk domain α-helices direct Drp spiral filament curvature

To determine the structural basis by which PfDyn2 organizes into a large-diameter curvature, we compared our high-resolution Drp structure with endocytic HsDyn1 (PDB: 7AX3). In an extended model (Fig. 3D) built from cryo-ET geometric parameters (Fig. 3C), this PfDyn2 spiral filament has an outer diameter of ∼105 nm, while HsDyn1 polymer (PDB: 7AX3) has a smaller outer diameter of ∼37 nm, consistent with the neck of budding vesicles. Because interface 2 forms a conserved core stalk-stalk dimer, we aligned PfDyn2 to HsDyn1 at interface 2 within both decameric segments (Fig. 3D-G) and placed the PfDyn2 atomic model into the cryo-ET-derived extended filament geometry to compare the curvatures of PfDyn2 and HsDyn1 in the context of their filament organization (Fig. 3D and E).

Aligning of PfDyn2 and HsDyn1 (PDB ID: 7AX3) revealed a difference in stalk domain placement that seemingly dictates filament curvature. Specifically, the stalk α1 and α4 helices, were positioned further away from the filament center than the analogous helices in HsDyn1(Fig. 3F-G). Notably, this region is critical for maintaining contacts for subsequent dimers given its contribution to the interface 1 oligomerization interface. The relative positions of α1 and α4 helices in PfDyn2 dimer 1 require a shift in the subsequent dimer 2 position causing the filament structure to occupy a more open placement (Fig. 3G). We observed similar shifts when comparing PfDyn2 stalk domain to additional high-resolution Drp structures across nucleotide and assembly states (HsDyn1; PDB IDs: 6DLU, 8SZ8, 3SNH; HsDrp1; PDB IDs: 4BEJ, 5WP9, 8V8T) (fig. S12), supporting that PfDyn2 α1 and α4 helix placement is a predictor of polymeric curvature. In conclusion, these comparisons suggest that differences in the positioning of the stalk domain α-helices potentially contribute to the reduced curvature and large diameter of Drp spiral filaments.

## Discussion

This study provides a structural mechanism for how an organelle fission Drp assembles into a large-diameter scaffold suited for organelle division. Using cryo-EM and cryo-ET, we characterized a homo-oligomeric Drp spiral filament that is heterogeneous in assembly parameters. Mutations that disrupt key oligomerization interfaces impaired protein assembly *in vitro* and reduced parasite viability *in vivo*, demonstrating the importance of the Drp polymeric scaffold. We demonstrated that PfDyn2 is a Drp and together, these findings link filament architecture, membrane engagement, and GTPase-driven membrane fission to organelle division. Importantly, the spiral scaffold revealed intrinsic filament geometries, including large-diameter and rung-offset states. Additionally, these data provide insight into the conformations Drps can sample to assemble scaffolds and deform underlying membranes. This provides a structural basis for how Drp filament geometry can be tuned to organelle-size substrates.

Polymer self-assembly is central to organelle remodeling and motivates structural studies of how these scaffolds are specialized for target membrane substrates. For organelle fission proteins, it is expected that larger organelle circumferences require Drp scaffolds tuned to encompass these organelles. Comparison of subunits from organelle Drp (e.g. PfDyn2) spiral filaments with those of endocytic vesicle Drp (e.g. HsDyn1) suggests that differences in stalk domain α-helices proximal to the oligomerization interface reduce filament curvature as subsequent subunits are added. This supports the idea that Drp scaffold curvature is encoded within the protein. Indeed, we observed PfDyn2 spiral filaments reaching diameters of 100 nm or more, which is within the range expected for *Plasmodium* mitochondria and the similarly sized apicoplast(*29*, *30*). The heterogeneity in spiral filaments observed may reflect the need to accommodate membranes across different constriction states.

Using cryo-ET, we observed a rung-offset spiral filament, a multi-rung filament in which successive rungs were offset rather than perfectly stacked, suggesting a potential constriction mechanism for large substrates. To quantify spiral filament architecture, we developed an analysis pipeline to extract geometric parameters from cryo-ET segmentations including radii, spiral pitch, and tilt angle. In contrast to a radial constriction model, a rung-offset spiral filament could narrow the encompassed membrane substrate through a shear-like deformation and potentially introduce bending stresses that enable fission. Geometrically, progressive rung offsets transform a circular cross-section into an ellipse, creating regions of relatively low and high curvature. This mechanism would be especially relevant for larger membrane substrates where substantial pre-constriction may be required to bring membranes into close apposition for fission. These observations are consistent with alternative fission models beyond radial constriction, including the theoretical predictions of a nonaxisymmetric deformation(*31*) and the tilted helix models(*32*, *33*). A rung-offset architecture also implies membrane engagement may be non-uniform along the polymer. It is tempting to speculate what dictates the extent of the rung offset, and whether nucleotide state, the presence of proteins, posttranslational modifications or the distribution of lipids direct specific spiral geometries.

Overall, we propose a model for Drp-mediated organelle fission that integrates our structural reconstructions with *in vitro* and cell-based studies (Fig. 4 and movie 17). First, Drps are recruited to organelles through direct interaction of a flexible lipid binding domain with anionic lipids and potentially involving adaptor proteins (Fig. 4A). Second, Drps assemble via their oligomerization interfaces into a large-diameter spiral filament scaffold, with lower curvature than HsDyn1, that is compatible with organelle-scale substrates. Third, the spiral filaments can adopt a rung-offset assembly, and we speculate that changes in the extent of the offset could narrow the encompassed membrane substrate introducing bending stress that facilitate membrane fission (Fig. 4B). Our spiral filaments sampled a range of curvatures and rung offsets, suggesting an encoded capacity to survey multiple geometric states that may be regulated by nucleotide binding and hydrolysis, engagement with specific membrane lipids, or other components of the organelle divisome (Fig. 4C). More generally, it is tempting to posit that the geometric flexibility we observed may help adapt Drps to binding distinct membrane regions and curvatures. Given, PfDyn2 is an essential protein and a candidate target for antimalarials, these findings furthermore inform development of structure-guided inhibitors. Finally, our work motivates comparative structural and biophysical studies across Drp family members and membrane substrates to define how scaffold curvature and geometry and cycles of nucleotide binding and hydrolysis drive the fission of organelles of different sizes and membrane topologies.

**Fig 4.**
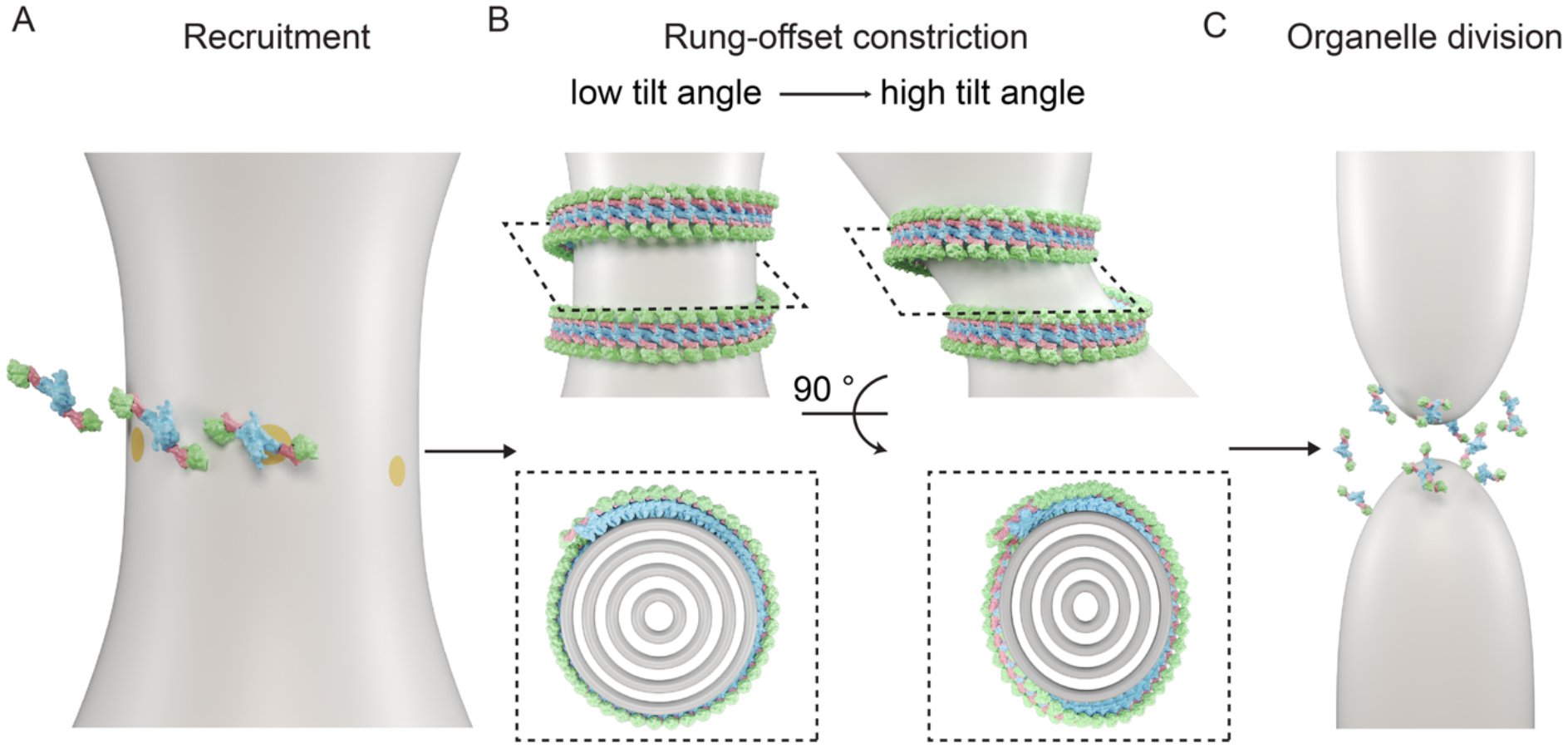
Model of organelle fission dynamin-related protein PfDyn2. **A.** Recruitment to the organelle membrane through binding to anionic membrane lipids. PfDyn2 domains are shown as GTPase domain (green), stalk domain (blue), and bundle signaling element (pink). Membrane is shown in gray, and anionic lipid targets in gold. **B.** Rung-offset oligomeric assembly of the filament. Left, low tilt angle assembly (side and cross-section views); right, high tilt assembly (side and cross-section views). **C.** Division of the organelle, producing two daughter organelles, followed by oligomer disassembly.

## Acknowledgements

We thank Jenny E. Hinshaw, Fred M. Hughson, Sabine Petry, Enrique De La Cruz, and Justin W. Taraska and all members of the Jimah lab for feedback and insightful discussions and feedback on the manuscript. We also thank Ana Daniela Dovleac for their technical expertise using Autodesk Maya. The authors acknowledge the use of Princeton’s Imaging and Analysis Center (IAC), which is partially supported by the Princeton Center for Complex Materials (PCCM), a National Science Foundation (NSF) Materials Research Science and Engineering Center (MRSEC, DMR-2011750) and thank especially Nan Yao, Paul Shao, John Schreiber. We would like to thank the Confocal Imaging Facility, a Nikon Center of Excellence, in the Department of Molecular Biology at Princeton University for instrument use and technical advice in particular Gary Laevsky and Sha Wang for assistance with light microscopy and the biophysics core at Princeton for their assistance with AUC. We thank Andrew R. Osborne at University College of London for the pA150 and pHTHplasmid; Sean T. Prigge at Johns Hopkins University for the rabbit anti-PfACP antibody. Finally, we thank Matthew Cahn for data management and cryo-EM software support. Molecular graphics and analyses performed with UCSF ChimeraX and Chimera, developed by the Resource for Biocomputing, Visualization, and Informatics at the University of California, San Francisco, ChimeraX with support from National Institutes of Health R01-GM129325 and the Office of Cyber Infrastructure and Computational Biology, National Institute of Allergy and Infectious Diseases and Chimera with support from NIH P41-GM103311.

## Author Contributions

Conceptualized and Supervised AAR, JRJ. Writing-original draft AAR, JRJ. Methodology AAR, AR, JB, MC, EZ, VGV, JRJ. Formal analysis and Writing Review & editing AAR, AR, JB, EZ, MC, PM, VGV, JRJ. Investigation AAR, AR, JB, EZ, MC, PM, VGV, JRJ. Validation EZ, PM. Visualization AAR, AR, JB, EZ, MC, VGV, JRJ. Software JB. Funding acquisition AR, EZ, JRJ.

## Data and materials availability

The cryo-EM Map and atomic coordinates will be deposited in the Electron Microscopy Data Bank. The Jupyter notebook is available upon request to the corresponding author. Plasmids are available upon request to the corresponding author. All study data are included in the article and/or the SI Appendix.

## Supplementary Materials

### Materials and Methods

#### Cloning

PfDyn2, PfDyn2 K39A, and interface mutants (interface 1: V337R/T341R/I662R/S330R; interface 2: E491A/N496A/S498A/K643A; interface 3: G405A/P406A/R407A/G408A) were purchased from GenScript in a pET-28a(+) plasmid. The PfDyn2 expression construct used for biochemical and structural studies contained the conservative substitution R537K, introduced during construct design to eliminate a predicted protease cleavage site, and is referred to as PfDyn2 WT. All site-directed mutagenesis was performed to yield ΔLBD (Δ495-605) using the QuikChange II XL Site-Directed Mutagenesis Kit (Agilent) according to the manufacturer’s protocols. All primers necessary to perform mutagenesis were purchased from Integrated DNA Technologies (IDT). Sanger sequencing was performed on the entire coding region to verify the correct coding sequence.

#### Protein Expression and Purification

PfDyn2 WT and mutant proteins were expressed in the *Escherichia coli* strain BL21(DE3). Cultures were grown in terrific broth to an OD_600_ of ∼1.8 and induced with 0.2 mM IPTG. Cultures were incubated overnight at 16 °C and shaking at 225 rpm. Bacterial cultures were spun at 5000 *x g* for 15 minutes to isolate the bacterial pellet. The bacterial pellet was stored at - 20 °C short term. For purification, the bacterial pellet was thawed and resuspended in cold lysis buffer (25 mL/L culture) (25 mM Hepes pH 8, 300 mM KCl, 5% glycerol, 1 mM Tris(2-carboxyethyl)phosphine) (TCEP), 0.5% Tergitol NP-40, 20 mM imidazole pH 8) supplemented with a protease inhibitor cocktail. Cells were disrupted on ice by sonication until homogenous. The crude cell extract was clarified by centrifugation at 40K *x g* at 4 °C in a Beckman Coulter Optima XE-100 Ultracentrifuge for 40 minutes. The supernatant was applied to 5 mL Ni-NTA beads (Gold Bio) pre-equilibrated in lysis buffer. After washing the column with lysis buffer (10 CVs), 3 additional washes were performed, approximately 10 CVs each, wash buffer 1 (25 mM HEPES pH 8, 500 mM KCl, 1 mM TCEP, 20 mM imidazole pH 8) wash 2 (25 mM HEPES pH 8, 1M KCl, 1 mM TCEP, 20 mM imidazole pH 8) and a final wash of wash buffer 1. PfDyn2 proteins were eluted from the Ni^2+^-column in 25 mM HEPES, 500 mM KCl, 1 mM TCEP, and 300 mM imidazole pH 8 (∼4-5 CV). All wash buffers and elution buffer were supplemented with the protease inhibitor cocktail. The elution was concentrated to 2 mL (Milipore Amicon® 30K MWCO) and loaded on a Superdex 200 increase 10/300 Gl (Cytiva) in 25 mM HEPES pH 8.0, 300 mM KCl, 1 mM TCEP, the largest molecular weight peaks were immediately pooled and diluted into Ni-elution buffer to 15 mL and concentrated and loaded onto Superose 6 (Cytiva) in 25 mM HEPES pH 8.0, 300 mM KCl, 1 mM TCEP. Proteins for structural studies were not concentrated and were stored short-term at 4 °C. Proteins for all other analyses were flash frozen and stored at −80 °C for long-term storage.

#### Preparation of Liposomes

1,2-dioleoyl-*sn*-glycero-3-phosphocholine (DOPC) 10 mg/mL, 1,2-dioleoyl-*sn*-glycero-3-(phospho-L-serine) (DOPS) 10 mg/mL, cardiolipin (CL) 10 mg/mL, all dissolved in chloroform, were purchased from Avanti Polar Lipids. Stock solutions of phospholipids were aliquoted into a glass tube, and the solvent was dried rapidly under a stream of argon while being warmed (∼50 °C). Lipids were further dried in a desiccator overnight before hydration in HCB150 buffer (20 mM HEPES pH 8, 150 mM KCl, 2 mM EGTA, 1 mM MgCl_2_). Lipids were extruded through 0.8 μm polycarbonate filters through the use of an Avanti Mini-extruder to generate unilamellar vesicles and stored at room temperature (RT) for less than 1 week.

#### Cryo-EM and Negative Stain Grid Preparation

Quantifoil® Grids R1.2/1.3 300 mesh were glow-discharged on both sides for 30 s, 15 mA using a Pelco EasiGlow™ Glow discharge cleaning system at 0.38 mBar. PfDyn2 (4 μL) (∼1 mg/mL) was assembled in a final reaction in approximately 20 mM HEPES pH 8, 260 mM KCl, 2 mM EGTA, 1 mM MgCl_2_, 0.85 mM TCEP, 0.08 mg/mL of DOPC (75%) and Cl (25%). Excess liquid was blotted for 5 s, 95% humidity, and 21 degrees °C using a GP2 (Leica) and plunged into liquid ethane. For negative stain, reactions were assembled identically to the above-described reaction in the presence of buffer or lipids as indicated in the figure legend. Formvar/Carbon 400 mesh, Cu grids were glow discharged also using a Pelco EasiGlow™ at 0.38 mBar and 15 mA though for only 10 s just before use. The reaction was incubated for 50 mins at RT, then 4 μL (∼1 mg/mL) was applied to the grid for an additional 10 mins (presence of lipids) or 30 sec (no lipids) before wicking away excess liquid using a Whatman 1 filter paper and performing one wash with UranyLess EM stain (Electron Microscopy Sciences) (4 μL) and then a second application of stain (4 μL) for 30 s at RT before again wicking away excess liquid.

#### Negative Stain Screening

The data was obtained on a Thermo Fisher™ Talos™ L120C equipped with a Ceta camera (Thermo Fisher) (120 kV). Images were collected using SerialEM(*34*) or collected automatically using SmartScope(*35*).

#### Cryo-EM Data Collection, Processing and Refinement

The data was obtained on a Thermo Fisher Krios microscope (300 kV) equipped with a Falcon 4i detector, Selectris X energy filter and a spherical aberration corrector at a pixel size of 0.8 Å/px and a dose of 50 e−/A^2^. Data was collected automatically using SmartScope(*35*). Aligned micrographs were imported and processed into CryoSPARC v4.3.1(*36*) and post-processed using CryoSPARC sharpening and visually assessed also using with DeepEMhancer(*37*) or local filtering. Atomic models were built into the maps with Chimera(*38*) and ChimeraX(*39*), Rosetta(*40–42*), Coot(*43*), Phenix(*44*), and PyMOL Version 3.1.6.1(*45*). Molecular modeling representation (Fig. 4) and model animation (Supplementary Movie S17) were performed in Autodesk Maya(*46*).

#### Cryo-ET Data Collection, Data Processing, and Segmentation

Tilt series were obtained on a Thermo Fisher Krios microscope (300 kV) equipped with a Falcon 4i detector, Selectris X energy filter and a spherical aberration corrector. Tilt series were obtained from –60° to 60° using a 3° interval using the PACEtomo scripts(*47*) inside of SerialEM(*47*) using a dose symmetric scheme(*48*). In all cases, the total electron dose was 120 e−/A^2^. Defocus was varied between –4 and –5 µm. Data processing was performed in Scipion. We preprocessed the tilt-series in MotionCorr for motion correction, prior to alignment in AreTomo(*49*). CTF estimation preprocessing and reconstruction was performed in iMOD(*50*), tomogram reconstruction was performed on 4x downsampled tomograms for a voxel size of 200. Supplementary movies S7-S13 were displayed using the ArtiaX plug-in(*51*, *52*) implemented ChimeraX. Segmentation for PfDyn2 spirals was performed on a representative tomograms in Ais(*53*) using a ∼ 100 manually picked positive and negative regions trained with VGGNet M network to generate a model which would be used on each tomogram.

#### Analysis of the Geometry of PfDyn2 Spirals

From the segmented PfDyn2 spirals, only the spirals containing more than 2 full rungs and following one direction were analyzed as any large kinks or breaks made the analysis impossible. Spiral was first converted from voxels to Cartesian coordinates with the axis represented as Angstrom. The spirals were manually aligned against the Z-axis to ensure a monotonic increase in Z. The centerline of the tilted spiral axis was calculated by averaging the position of the point using a rolling window of 600 Å. A best fit line was calculated through the centerline coordinates, defining the filament axis. The tilt angle was determined as the angle between this filament axis and the Z axis of the Cartesian coordinate system. The spiral radius was calculated by fitting a Gaussian of the distance of each voxel coordinate to the centerline position within each voxel z-plane. The inner and outer radius of the spiral were defined from the ± 1 standard deviation from the gaussian fit. To calculate the inter-rung distance, we calculated the number of times the spiral crossed the centerline to obtain the number of half turns which was converted to full turns. Then the inter-rung distance was obtained by dividing the total length of the spiral by the number of turns. All geometric parameters were calculated from 10 Ais segmented spirals.

The geometrical parameters of the tilted spirals were applied to the cryo-EM atomic structure. We first extracted the coordinate of the D359 residue in each of the 5 repeats of the atomic structure. The coordinates were used in two ways: estimate the radius of the spiral from the fit of a circle to the arc of the coordinate and estimate the average spacing between each PfDyn2 dimer. Using these two metrics with the average tilt of the spiral and rung offset from the segmented spirals, a spiral of evenly spaced points was generated. Finally, the atomic model was aligned to each set of 5 points from the generated points to generate the final spiral atomic model.

#### Analytical Ultracentrifugation

Sedimentation velocity experiments were carried out in an Optima AUC (Beckman Coulter, Inc.) equipped with a UV-Vis detection module. Sedimentation profiles were measured at 280 nm using the standard 12 mm double sector centerpieces filled with 400-430 µL sample in a buffer containing 25 mM HEPES pH 8, 300 mM KCl, 1 mM TCEP. All the velocity experiments were carried at 25K rpm and at 20 °C using an An-50 Ti rotor. The sedimentation analysis was carried using the continuous *c*(*s*) distributions model in SEDFIT(*54*). Partial specific volume for the protein, buffer density and viscosity were calculated using the program SEDNTERP(*55*) and were used to correct experimental *s*-values to *s*_20,*w*_. Analyses were performed using SEDFIT and the program GUSSI (http://biophysics.swmed.edu/MBR/software.html, provided by C. Brautigam). Figures were prepared using GUSSI.

#### *Plasmodium falciparum* Culturing and Transfection

The 3D7 strain of *P. falciparum*, obtained from the BEI resources (NIH, USA), was used for all experiments. Parasites were cultured in RPMI-1640 (Sigma) supplemented with 25 mM HEPES (Sigma), 0.21% sodium bicarbonate (Sigma), 50 mg/L hypoxanthine (Sigma), and 0.5% Albumax (Invitrogen) under 5% CO2 and 5% O2 at 37°C in a humidifier incubator(*56*). Packed RBCs were obtained from the American Red Cross. *P. falciparum* was co-transfected with the PfDyn2-GFP construct cloned into the pA150 plasmid (gift from Andrew Osborne lab, University College of London) along with the PHTH plasmid(*57*). PfDyn2 wild-type, oligomerization interface mutant, GTPase mutant, and lipid-binding domain (LBD) mutant genes were cloned into the pA150 plasmid at the AvrII and BglII restriction sites. These constructs were designed to utilize the piggyBac transposon-mediated integration strategy for ectopic expression of the proteins. Standard transfection protocol was followed and for plasmid selection, 5 nM WR99210 (Jacobus Pharmaceuticals, Princeton, NJ) drug was added each day starting one day posttransfection and continued for four weeks. Transgenic parasites were subsequently maintained under continuous selection with 2.5 nM WR99210.

#### Western Blot

RBCs from a 10 mL schizont stage culture were suspended in 1 mL of 0.25% (w/v) saponin in PBS to lyse the RBC membranes for 5 minutes on ice. The released parasites were pelleted at 1,500 × *g* for 3 min and washed five times in cold PBS with cOmplete, EDTA-free Protease Inhibitor Cocktail (Sigma). The parasite pellet was solubilized with RIPA buffer (50 mM Tris-HCl pH 7.4, 150 mM NaCl, 1% NP-40, 0.5-1% sodium deoxycholate, and 0.1% SDS). 15 μL aliquots were run on a TGX precast (1-14%) SDS-polyacrylamide gel (BioRad) and the resolved proteins were wet transferred to PVDF membranes. The membranes were incubated in blocking buffer (5% skim milk in PBS), followed by overnight incubation at 4 °C in blocking buffer containing rabbit anti-GFP primary antibody (1:2000) (Rockland). The membranes were washed with PBST, followed by incubation for 1 hour at RT with goat anti-rabbit IgG secondary antibody (1:1000) (Thermo Fisher). Bands were developed with enhanced chemiluminescence (ECL) substrate (Pierce™ Thermo Fisher Scientific™). Finally, the chemiluminescence signal was detected using an Azure 600 imaging system.

#### Immunofluorescence Assays

Isolated schizonts were fixed on the poly-L-lysine-coated coverslip (Fisher Scientific) with 4% paraformaldehyde (PFA) for 15 min. Following fixation, coverslips were washed three times in PBS, parasites permeabilized with 0.1% Triton X-100 in 1× PBS for 10 min and washed three times in PBS. Coverslips were blocked in 3% (w/v) BSA in PBS for 1 h at RT. Primary antibodies were diluted in blocking solution and coverslips were incubated with primary antibodies for overnight at 4 °C. Coverslips were washed three times with PBS and secondary antibodies were diluted in 3% BSA-PBS and applied for 1 h at RT. Hoechst 33342 (250 nM) (Thermo Fisher) was added to the secondary antibody. Coverslips were washed thrice with PBS, and coverslips were mounted with VectaShield (Vector Laboratories). Parasites were visualized on a Nikon TIRF Super Resolution and Nikon Ti2 Inverted Microscope with Yokogawa W1 and SoRa Module (W1X2). Dilutions for primary antibodies were as follows: rabbit anti-PfACP 1:200 (gift from Sean T prigge, Johns Hopkins, USA), mouse anti-GFP 1:200 (Thermo Fisher), and 250 nM Mito Tracker red CMXRose (Thermo Fisher).

#### Ultrastructure Expansion Microscopy

For expansion microscopy, we followed the published protocol. Briefly, Synchronized PfDyn2-GFP late trophozoites were placed on poly-L-lysine-coated coverslips for 20 minutes at room temperature, settled in one well of a 24-well plate. Before fixing, parasites were incubated with 300 nM Mito Tracker red CMXRose to label the live mitochondria. Parasites were then fixed with 4% PFA for 20 minutes at 37°C and were washed three times with PBS. Following fixation, the coverslips were incubated with formaldehyde/acrylamide (FA/AA) overnight at 37°C. Gels were polymerized with ammonium persulfate (APS) and N,N,N’, N’-tetramethylethylenediamine (TEMED), and mixed with a previously made monomer solution containing acrylate, acrylamide, and N, N’-methylenebisacrylamide (BIS). The monomer solution was placed as a droplet on a clean parafilm. Coverslips were then placed over this drop of the TEMED/APS/monomer solution. The coverslips were incubated at 37°C for an hour. Coverslips/gels were then placed in 2 mL of denaturation buffer (in one well of a 6-well plate) and were incubated with denaturation buffer for 15 minutes with agitation at room temperature. After gel detachment, gels were incubated for 90 more minutes at 95°C in a 1.5-mL Eppendorf tube filled with denaturation buffer. Gels were placed in a 10 cm dish filled with ddH_2_O. ddH_2_O was replaced after 30 minutes, twice. Gels were then incubated in ddH_2_O overnight. The next morning, gels were washed in PBS twice for 15 minutes each, then incubated in 3% BSA-PBS for 30 minutes at room temperature. Primary antibodies were incubated overnight at 4°C in 1 ml of 3% BSA in PBS. Primary antibodies were used at the following dilutions: rabbit anti-ACP (1:200), mouse anti-GFP (1:200). The next day, gels were washed three times with PBST for 10 minutes at room temperature with agitation. Gels were then incubated in 1 mL of PBS with secondary antibodies, including AlexaFluor 405 (1:500), AlexaFluor 455 (1:500) and NHS ester 405 (1:1000) protected from light, with agitation at room temperature. After 2 h of secondary antibody incubation, gels were washed three times with PBS, then placed in a 10 cm dish filled with ddH_2_O. Water was replaced after 30 minutes, twice, and gels were allowed to expand overnight before imaging on a Nikon Ti2 Inverted Microscope with Yokogawa W1 and SoRa Module (W1X2) with 60× magnification objective and a numerical aperture of 1.4.

#### *In vitro* Malaria Parasite Growth Assay

100 µl of a highly synchronized ring stage parasite culture with a 2% hematocrit and an initial parasitemia of 0.5% was set up in a 96-well plate. Prior to performing the assay, the plates were frozen and kept at −80°C. Pipetting was used to mix each sample after the plates were thawed for two hours at room temperature. In short, 100 μL of the culture was moved to a fresh 96-well plate, and then 100 μL lysis buffer (containing Tris pH 7.5 20 mM, EDTA 5 mM, saponin (0.008% w/v), Triton X-100 (0.08% w/v), 1:100,000 dilution of Hoechst 33342 was added. The 96-well plates were incubated in the dark for 30 min and then centrifuged at 4,000 rpm for 10 min. After centrifugation, the excess fluorochrome solution was removed, and 100 μl of 1× phosphate-buffered saline (PBS; pH 7.4) was added to each well. Fluorescence was measured using a multimode plate reader (Spectramax iD5 from Molecular Devices) with excitation and emission wavelengths of 355 and 460 nm, respectively. Each condition was screened in 6 replicates. Results were processed in GraphPad Prism 10.

#### Lipid Blot Overlay Assays

PfDyn2 WT and mutants binding to lipid strips was performed as previously described(*58*, *59*) and per manufacturer’s recommended protocol. Membrane strips (Echelon Biosciences, Inc) were incubated in blocking solution (10 mM HEPES pH 8.0, 150 mM KCl, 0.1% Tween-20, and 3% bovine serum albumin) overnight at 4 °C. Purified PfDyn2 WT or mutants was added to a membrane (0.6 μg or as noted in the figure legend) in blocking solution for 1 h at RT. Membranes were then treated with 1:1500 dilution of primary antibody (6-His tag mouse anti-tag; Invitrogen) in blocking solution for 1 h at RT. The membrane was subjected to 1:10,000 dilution of secondary antibody (Goat anti-mouse IgG Secondary Antibody) in blocking solution for 1 h at RT. The membrane was washed three times between each step with wash solution (10 mM HEPES pH 8.0, 150 mM KCl, 0.1% Tween-20) and developed with enhanced chemiluminescence (ECL) substrate (Pierce™ Thermo Fisher™ Scientific). Finally, the chemiluminescence signal was detected using an Azure 600 imaging system. Quantification of signal intensity was performed in BioRad ImageLab™ and presented using GraphPad Prism 10. Three biological replicates were performed images shown are representative and quantifications were derived from triplicate assays.

#### Malachite Green GTPase Assay

PfDyn2 WT (2 µM) or ΔLBD (2 µM) were incubated with 500 µM Guanosine-5’-triphosphate (GTP) for time points of 1, 5, 10, 15, 20 and 30 minutes and reactions were stopped with 0.5 M EDTA in a final buffer of HCB 150. Assays using PfDyn2 WT compared to PfDyn2 K39A were performed identically as described above with the following exception: 1.5 µM protein, 30-minute time point. For each assay shown, 3 independent assays were performed for each of the 3 biological replicates generated (PfDyn2 WT and ΔLBD), while comparisons of PfDyn2 K39A in comparison to PfDyn2 WT were performed with a single independent assay for each of the 3 biological replicates. Activity of each PfDyn2 construct was calculated using Malachite green colorimetric assay measuring absorbance at 620 nm. Results were processed in GraphPad Prism 10 and plot using non-linear regression. Final GTPase activity was extracted as an average slope increment of non-linear regression curve and plotted in column representation. Michaelis-Menten constants were calculated the averages of three biological replicates performed in three technical replicates. Error bars represent standard error of the mean.

#### Sedimentation Assay

Sedimentation assays were conducted similar to what has been described previously(*60*, *61*). Protein (1.5 µM) was incubated at RT with DOPS (450 µM), or 20% DOPS/ 50% DOPC/ 30% 1,2-dioleoyl-sn-glycero-3-phosphoethanolamine (DOPE) (450 µM) as noted in the figure legend, or buffer for 15 minutes. The mixtures were then spun at 48000 rpm (100k *x g*) for 30 min in an ultracentrifuge using a TLA-100 rotor in the Optima™ MAX-XP Benchtop Ultracentrifuge (Beckman Coulter). The supernatant and pellet fractions were separated; the pellet fraction was resuspended in equal volume of HCB 150 warmed buffer (∼50 °C) for 1 minute to promote pellet resuspension then rigorously pipetted. The supernatant and resuspended pellets were immediately mixed with 2x SDS-PAGE loading dye. These samples were run on a 4-20% Mini-PROTEAN® TGX™ Precast Protein Gels (Bio Rad) and visualized with a Coomassie alternative dye (Bulldog). Gels were scanned using an Azure imaging system and densitometry analysis was performed using ImageLab (BioRad) and presented using GraphPad Prism 10. Quantification of sedimentation assay performed in technical duplicates from three biological replicates. Error bars are standard deviation.

#### Supported Membrane Tubes (SMrT Templates)

Appropriate volumes of lipid stocks (Avanti Polar Lipids) and *p*-Texas Red DHPE isomer (Invitrogen) (99:1 mol%) were aliquoted into glass vials, diluted to a final concentration of 1 mM in chloroform, and stored at −20 °C for up to two months. *p*-Texas Red DHPE isomer was separated from a mixed isomer stock of Texas red DHPE using thin-layer chromatography on silica gel plates (Sigma) as described earlier, except that methanol was used as the solvent phase(*62*, *63*). A small aliquot of lipid stock (∼1 nmol of total lipid) was spotted on a PEGylated glass coverslip and kept under high vacuum for in excess of 5 min to remove all traces of chloroform. A ∼33.6 μL flow cell (Bioptechs) was assembled by placing a 0.1-mm silicone spacer between the PEGylated coverslip and a non-coated slide. The flow cell was filled with filtered and degassed assay buffer (HKS buffer: 20 mM HEPES pH 7.5 and 150 mM KCl supplemented with an HKS oxygen scavenger mixture: 0.2 mg/mL glucose oxidase, 0.035 mg/mL catalase, 4.5 mg/mL glucose, and 1 mM DTT) and left undisturbed for 10 min at RT. Hydration of the dry lipid causes the formation of large vesicles inside the chamber. Supported membrane tubes were created by flowing excess assay buffer at rate (∼2 mm/s particle velocity). SMrT templates were judged ready for experiments when the entire membrane reservoir was extruded into tubes that remained lightly tethered to the coverslip surface, even in the absence of external buffer flow.

Excess lipids were rinsed with 1 mL of assay buffer. For GTP-dependent fission assays, the PfDyn2 assembly reaction was monitored in real time by flowing in 300 μL of PfDyn2 (0.5 μM), then flowing assay buffer supplemented with 1 mM GTP. For hydrolysis dependency assays, PfDyn2 assembly reaction was monitored in real time by flowing in 300 μL of PfDyn2 (0.5 μM), then flowing assay buffer supplemented with 1 mM β,γ-methyleneguanosine 5′-triphosphate (GMPPCP). The flow cell was then rinsed with 300 μL of assay buffer before flowing assay buffer supplemented with 1 mM GTP. Control experiments were performed using the same flow sequence as described above using only assay buffer in place of GTP:buffer mix. All reactions were carried out at RT. Fluorescence imaging was carried out on a Leica DMi8 inverted microscope through a 100×, 1.4 NA oil-immersion objective (Leica). Fluorescent probes were excited with an LED light source (Leica, LED|3), and fluorescence emission was collected through single-band pass filters (Leica) with excitation/emission wavelength band pass of 546 ± 10 nm /585 ± 40 nm for Texas Red on an K5 sCMOS camera (Leica). Image acquisition was controlled by the LAS-X software (Leica).

**Fig. S1.**
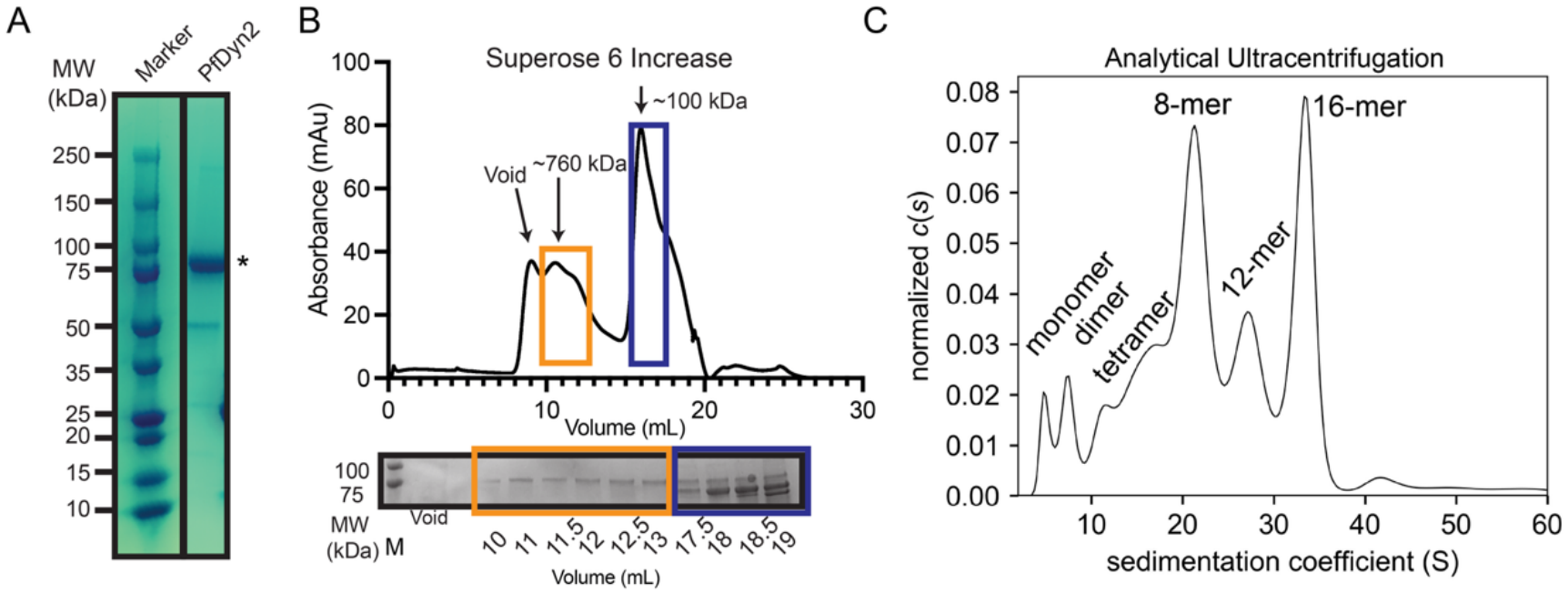
Purification and oligomerization analysis of PfDyn2. **A.** SDS-PAGE analysis of purified PfDyn2 stained with a Coomassie alternative. Molecular weight, MW. The asterisk indicates the band corresponding to PfDyn2 full-length protein. **B.** Size-exclusion chromatography and Coomassie alternative stained SDS-PAGE of Superose 6 Increase 10/300 GL run of PfDyn2. Gel contrast adjusted for clarity. Orange boxed fractions indicate protein used for analysis, blue boxed fractions indicate discarded contamination fractions. **C.** Normalized sedimentation coefficient distributions (c(s)) of PfDyn2 WT. The protein concentration was approximately 0.5 mg/mL. Sedimentation velocity Analytical Ultracentrifugation (AUC) data were fitted to a continuous sedimentation coefficient distribution (c(s)) model using SEDFIT software.

**Fig. S2.**
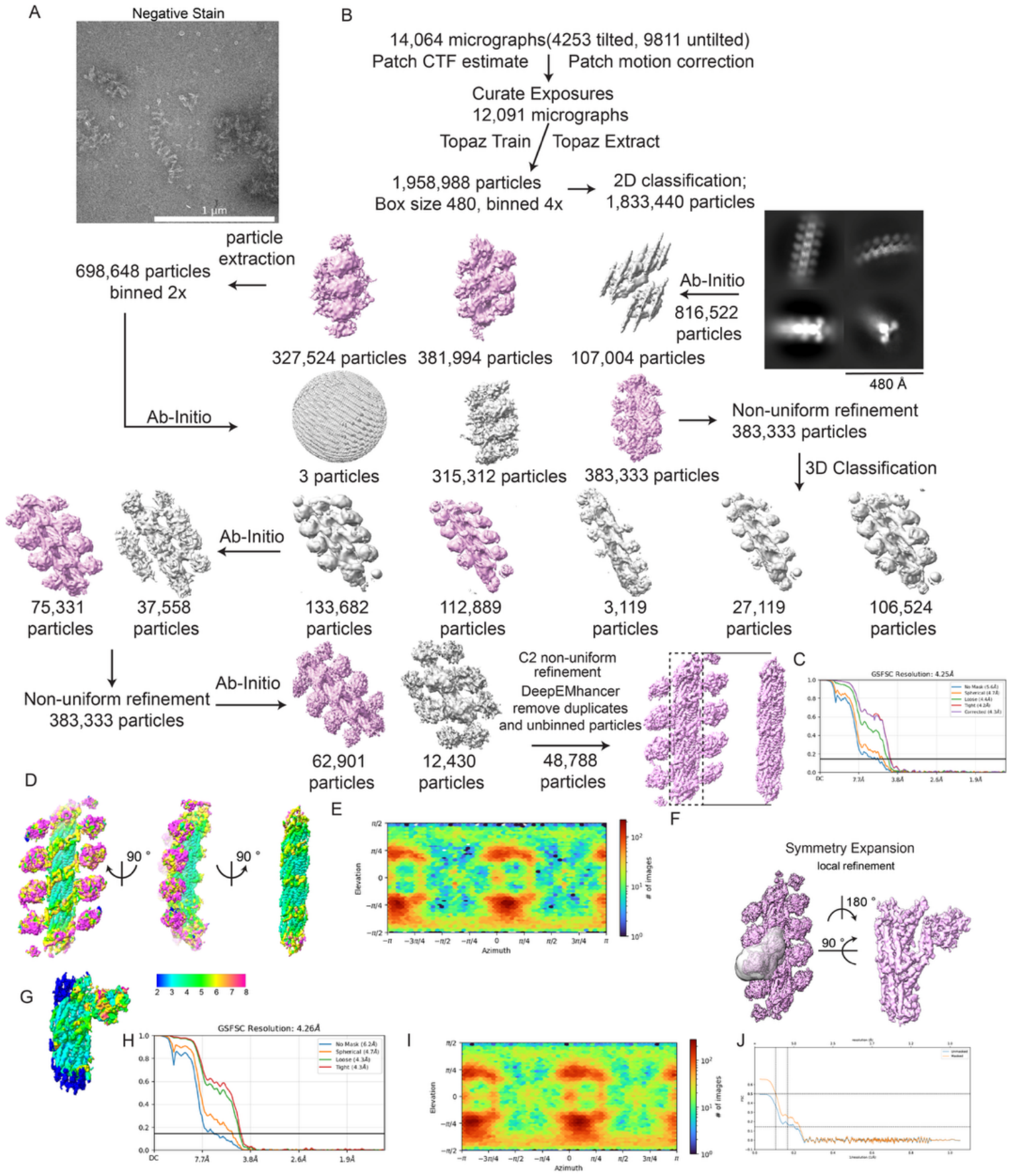
Representative negative stain and Cryo-EM processing pipeline, data quality, and map interpretation. **A.** Representative micrographs of PfDyn2 APO negative stain EM. **B.** Flow chart representation of cryo-EM data processing. All processing was performed in CryoSPARC and enhanced with postprocessing in DeepEMhancer. All images were generated in ChimeraX. Maps in pink were used for subsequent processing and those particles associated with gray colored volumes were discarded. **C.** Fourier Shell Correlation (FSC) curves estimating the resolution of the final 3D reconstruction prior to postprocessing. **D.** Local resolution map of APO PfDyn2. A scale bar colored according to local resolution of the cryo-EM map. **E.** Angular distribution plot. **F.** Masked monomer of PfDyn2 was subject to symmetry expansion and subsequent local refinement and postprocessed with DeepEMhancer. **G.** Local resolution map of APO PfDyn2. Scale bar colored according to local resolution of the cryo-EM map. **H.** Fourier Shell Correlation (FSC) curves estimating the resolution of the final 3D reconstruction prior to postprocessing. **I.** Angular distribution plot. **J.** Phenix output of model-to-map. Vertical line estimates resolution at FSC 0.5. Two horizontal lines indicate FSC of 0.5 and gold standard FSC of 0.143.

**Fig. S3.**
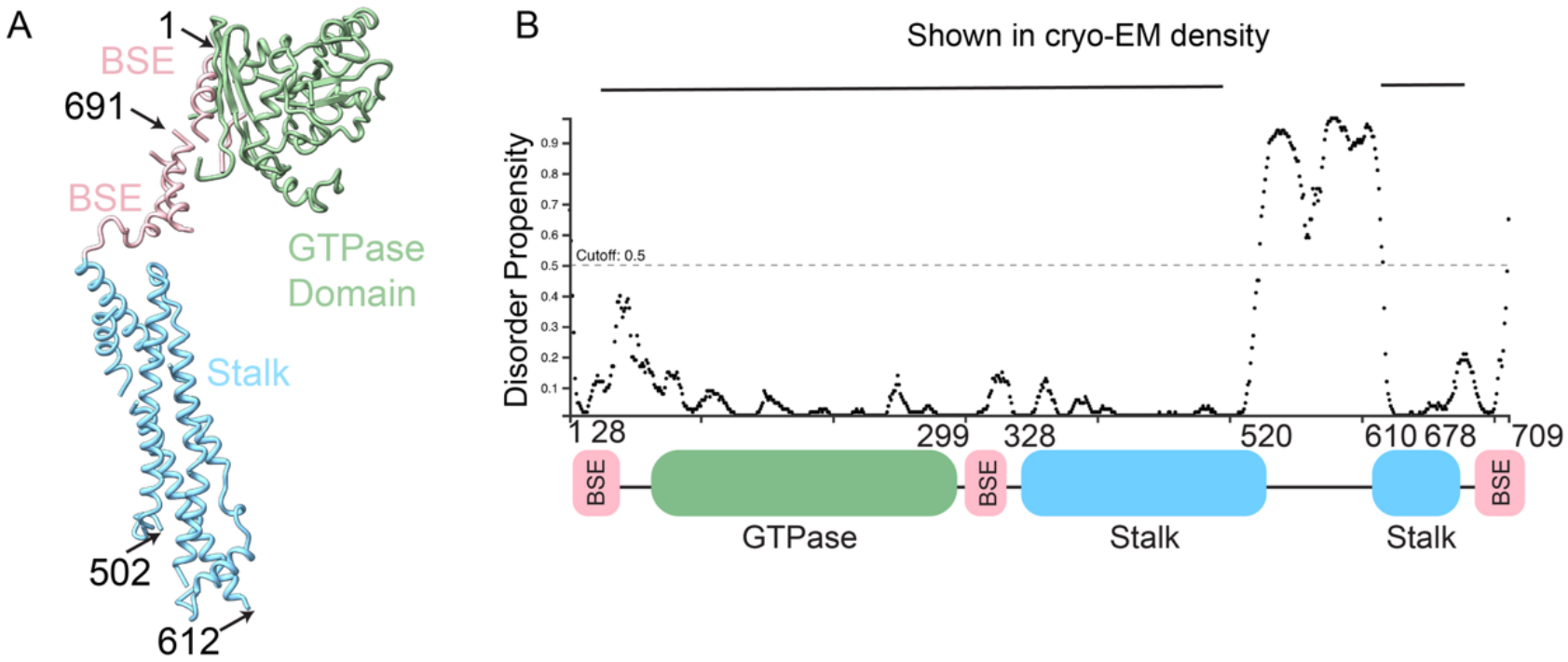
Disopred3 and monomer analysis of cryo-EM map. **A.** Cartoon representation of PfDyn2 domains of colored as in Fig. 1A. **B.** DISOPRED3 prediction of PfDyn2 and corresponding domain schematic and residues visible in cryo-EM density are indicated by a black line above the DISOPRED3 prediction.

**Fig. S4.**
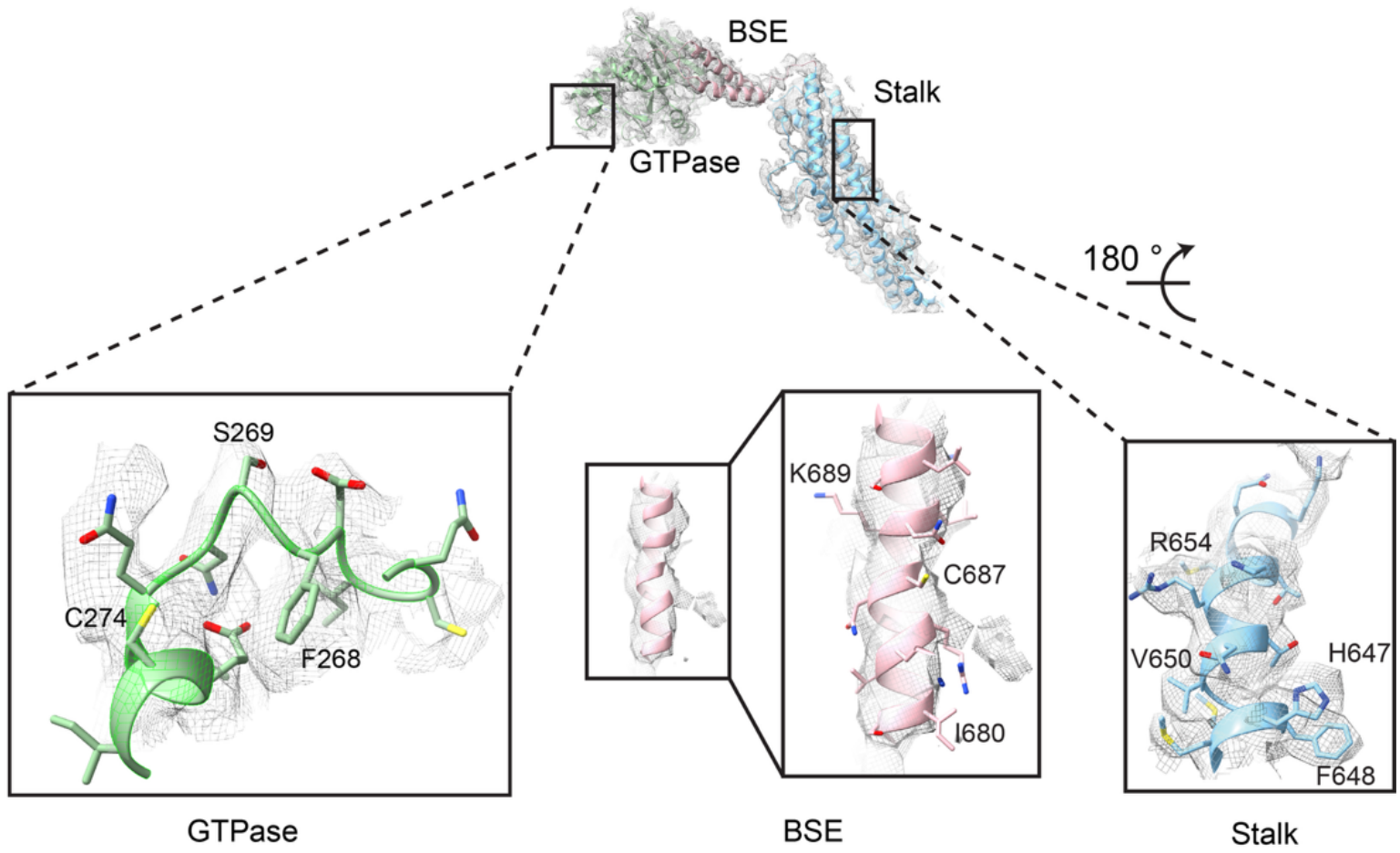
Zoom-in of PfDyn2 locally refined monomer for the GTPase, BSE and Stalk domains. Cryo-EM map (mesh) in ChimeraX of a cartoon representation of the atomic model colored by domain representation corresponding to the coloring in Fig. 1A. The regions highlighted are: (1) the GTPase domain, residues (264–275) (left), (2) the BSE domain, residues 678-690 (middle), and (3) the stalk domain, residues 646-659 (right).

**Fig. S5.**
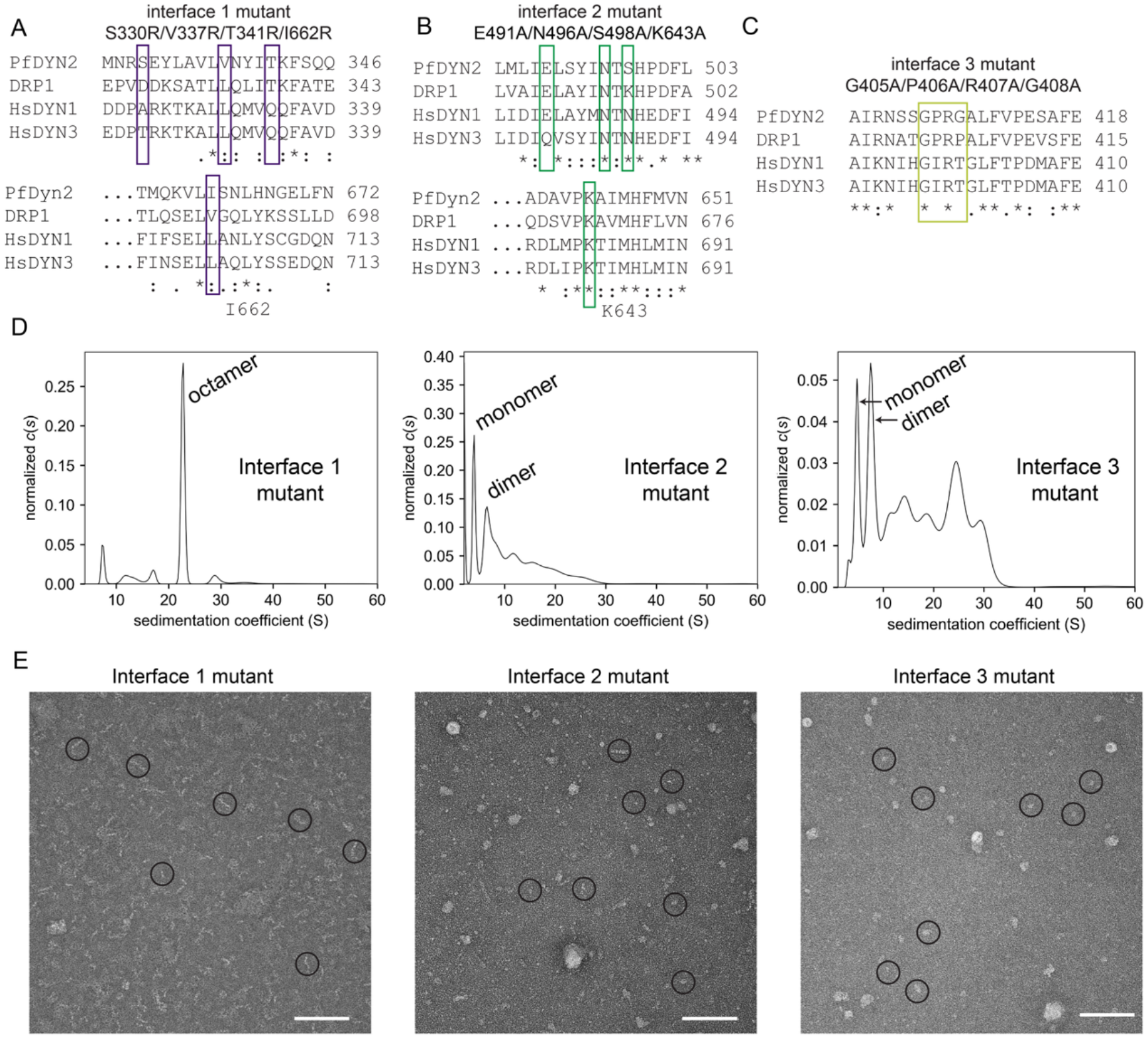
PfDyn2 interface mutation analysis. **A-C.** ClustalOmega analysis sequence alignments of interfaces 1, 2, and 3. Alignment of residues at each interface which were mutated are highlighted. Interface 1 mutation S330R/V337R/T341R/I662R (green rectangles), interface 2 mutation E491A/N496A/S498A/K643A (orange rectangles), and interface 3 mutation G405A/P406A/R407A/G408A (blue rectangles). **D.** Normalized sedimentation coefficient distributions (c(s)) of PfDyn2 interface 1 mutation (left), interface 2 mutation (middle), and interface 3 mutation (right). The protein concentration was 0.5 mg/mL. Sedimentation velocity analytical ultracentrifugation (AUC) data were fitted to a continuous sedimentation coefficient distribution (c(s)) model using SEDFIT software. **E.** Representative negative stain EM micrographs of PfDyn2 interface 1, 2, and 3 mutations.

**Fig. S6.**
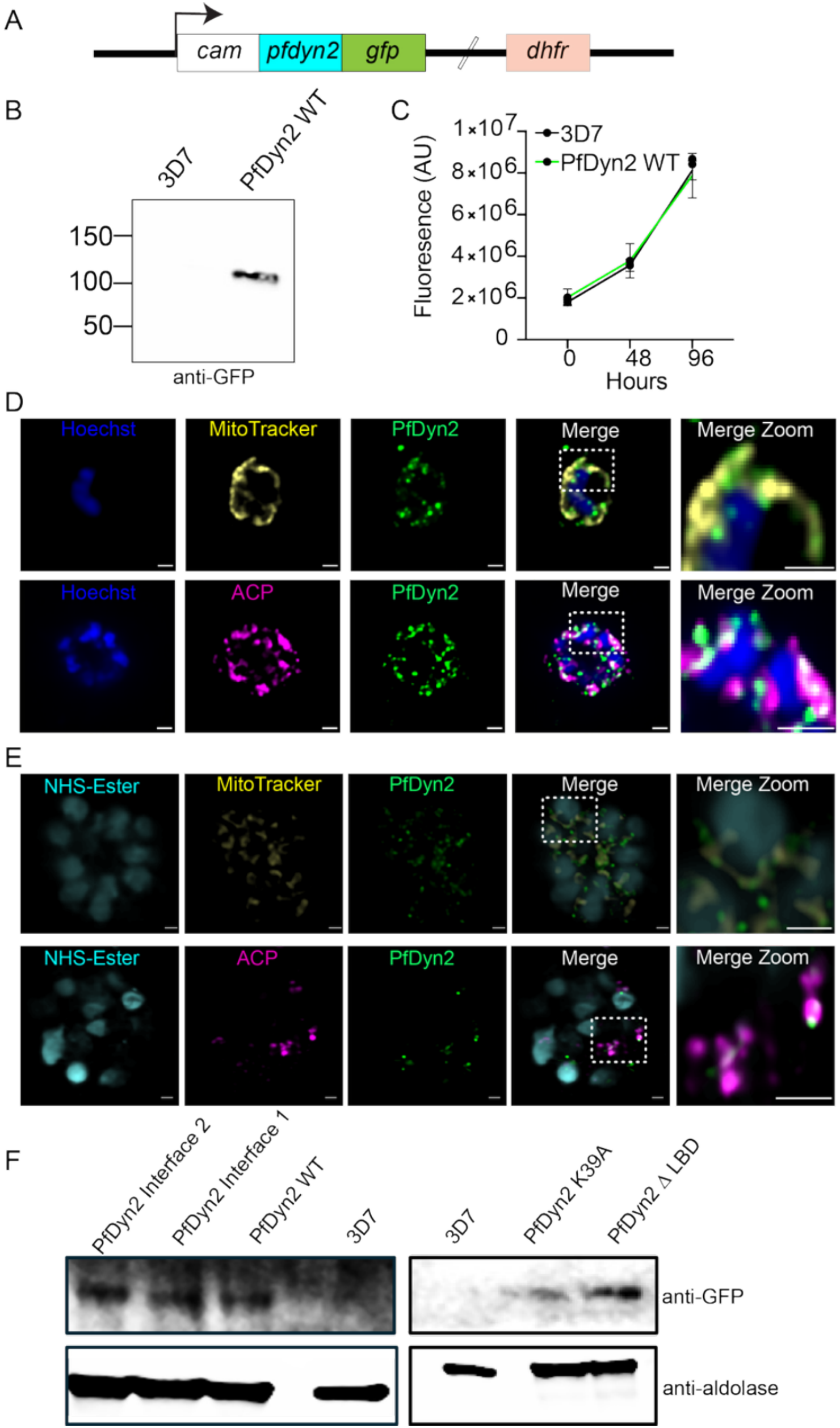
PfDyn2-GFP transgenic reporter localizes to apicoplast and mitochondria and parasites expressing PfDyn2 mutations have decreased fitness. **A.** Schematic representation of PfDyn2 under a calmodulin (cam) promoter. **B.** Representative image of an anti-GFP western blot analysis of PfDyn2-GFP expression in the transgenic parasite. **C.** Growth assay of parental 3D7 cell lines and PfDyn2 WT parasites. Parasite growth was measured using a Hoechst-based fluorescence assay over two asexual life cycles, starting at 0.5% parasitemia and 2% hematocrit. PfDyn2 mutant parasite lines exhibited no significant growth defects (*p*-value =0.6810) compared with PfDyn2 WT expressing parasites and the parental 3D7 line. **D.** Immunofluorescence assay (IFA) images of PfDyn2-GFP localization in the mitochondria and apicoplast in the schizont stage. PfDyn2 was probed with anti-GFP. The apicoplast was probed with anti-ACP (acyl carrier protein). Mitochondria were probed with MitoTracker red (MT). Nuclei were stained with Hoechst. Scale bar= 1μm. Pearson correlation coefficient (PCC) values indicate the degree of spatial co-localization between the two signals and were determined with respect to fluorescence intensity of GFP (Alexa Fluor 488) vs mitochondria (MT) and apicoplast (anti-ACP Alexa Fluor 555), respectively. Pearson’s correlation of PfDyn2-GFP with ACP is 0.81 ± 0.026 (n=15), significantly higher than PfDyn2 correlation with Hoescht (*p*< 0.0001) and Pearson’s correlation of PfDyn2-GFP with mitotracker (mitochondria) is 0.759 ± 0.045 (n=15), significantly higher than PfDyn2 correlation with Hoescht (*p*< 0.0001). PC analysis was performed using NES module. PCC values presented as average ± standard deviation. **E.** The Ultrastructure Expansion Microscopy image shows that PfDyn2-GFP colocalizes with the apicoplast marker (ACP) and the mitochondria marker (Mito tracker Red) in the late Schizont stage. NHS-ester 405 was used to probe cell protein. Images captured by Super Resolution Nikon Ti2 Inverted Microscope with Yokogawa W1 and SoRa Module (W1X2). Scale bar 1 μM. **F.** Western blot analysis confirming expression of PfDyn2 and its mutant variants in transgenic parasite lines. Whole-cell lysates from the indicated lines, including: PfDyn2-GFP WT, PfDyn2-GFP Interface 1, PfDyn2-GFP Interface 2, PfDyn2-GFP K39A, PfDyn2-GFP ΔLBD. Western blots were probed with an anti-GFP antibody to detect GFP-tagged proteins. Anti-Pf aldolase antibody was used as a loading control.

**Fig. S7.**
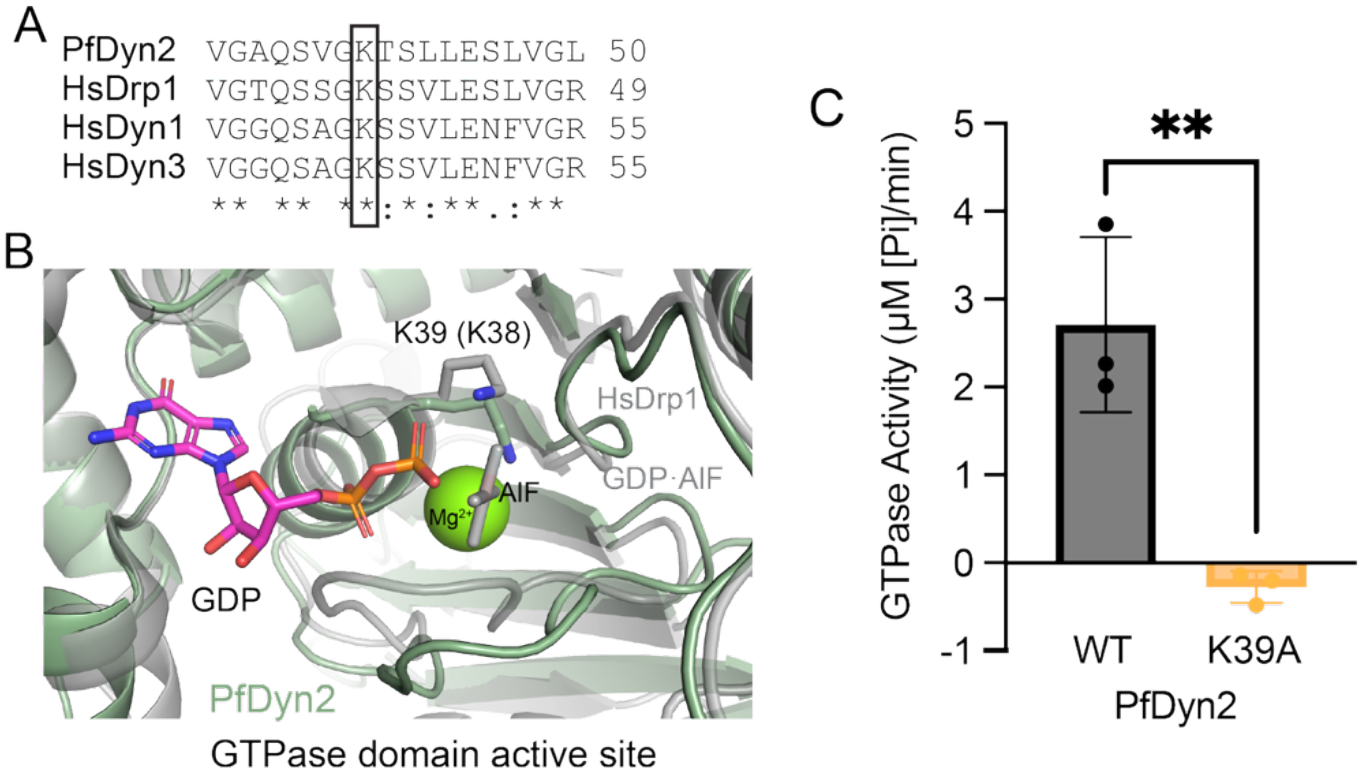
PfDyn2 conserved GTPase domain and GTPase activity. **A**. ClustalOmega analysis of sequence around the predicted GTP binding active site.**B.** GDP•AlF modeled into the active site in PfDyn2 WT using an alignment of PDB ID: 3W6P chain A (HsDrp1 residue K38 shown in paratheses) with an RMSD of 1.611 Å. **C.** PfDyn2 WT (1.5 μM) and PfDyn2 K39A (1.5 μM) GTPase activity in the presence of 0.5 mM GTP at 30 mins, *p*-value < 0.005.

**Fig. S8.**
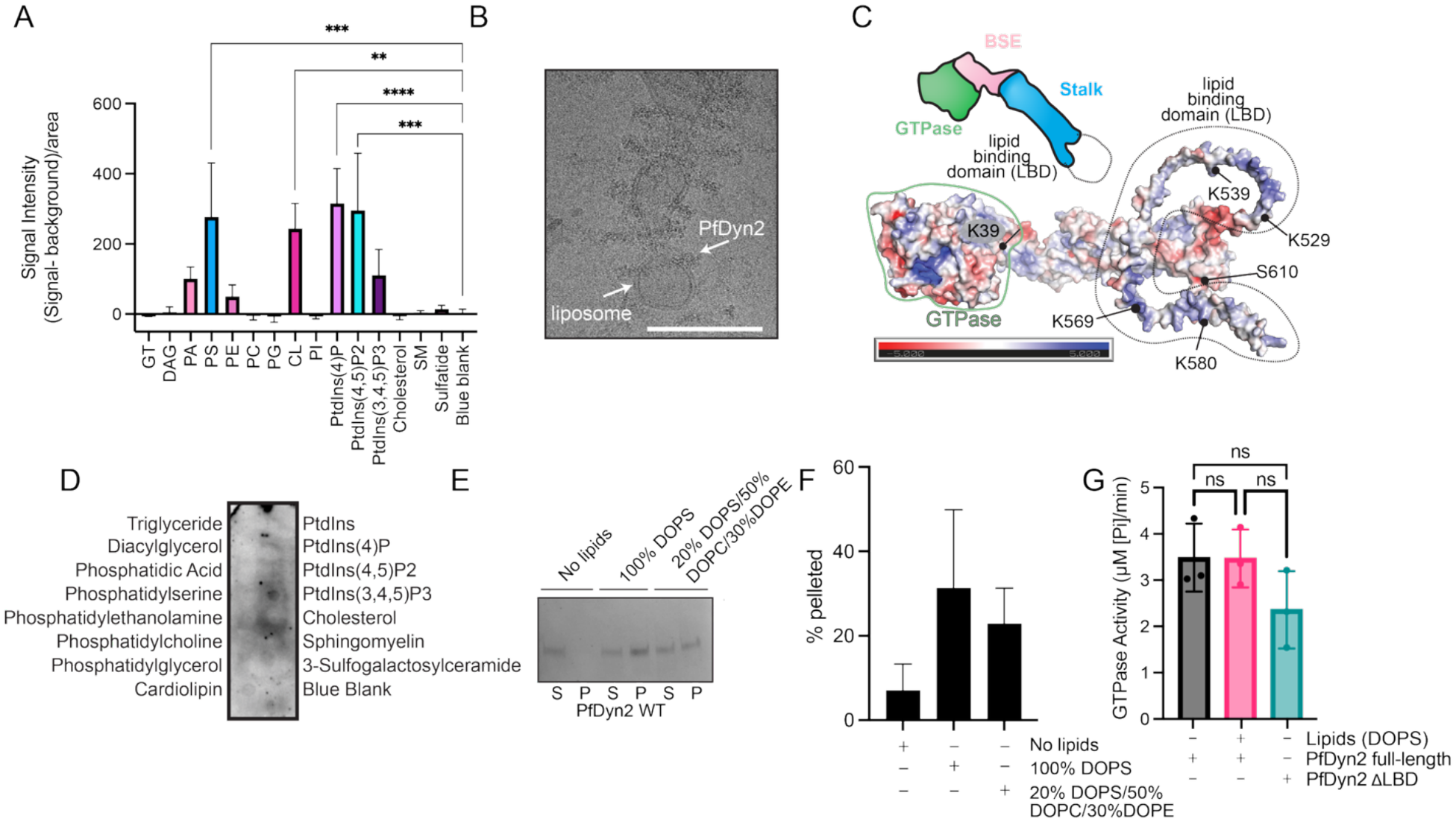
Analysis of PfDyn2 lipid binding. **A.** Quantification of the chemiluminescence signal intensity of a triplicate PLO experiment (corresponding to Fig. 2C) with one of three biological replicates quantified. Error bars are standard deviation. Asterisks are **p=0.0016, ***p=0.0001, ****p<0.0001. Lipid names abbreviated as in Fig. 2C. **B.** Representative cryo-EM micrograph of PfDyn2 filaments around DOPC (75%) and Cl (25%) liposomes. White scale bar is 100 nm. **C.** Electrostatics surface potentials representation of the AlphaFold(*9*) predicted PfDyn2 monomeric structure calculated with APBS PyMol plug-in(*64*) with the cartoon schematic of the domain structure from Fig. 1A, colored accordingly. **D.** Membrane lipid strips were incubated with PfDyn2 Δ lipid binding domain (LBD) (60 μg). The membrane is representative of three biological replicates. **E.** SDS-PAGE gel of a sedimentation assay for PfDyn2 WT (1.5 mM) in the pellet (P) or supernatant (S) fraction in the presence or absence of 100% DOPS liposomes or 20% DOPS/50% DOPC /30% DOPE (450 μM). Gel contrast was adjusted for clarity. **F.** Quantification of sedimentation assays performed from three biological replicates. Error bars are standard deviation. **G.** Comparison of GTPase activity of PfDyn2 WT and PfDyn2 ΔLBD (2 μM) at 0.5 mM GTP at a 30 min time point. Results are the average of three biological replicates performed in a technical triplicate. Error bars represent standard error of the mean.

**Fig. S9.**
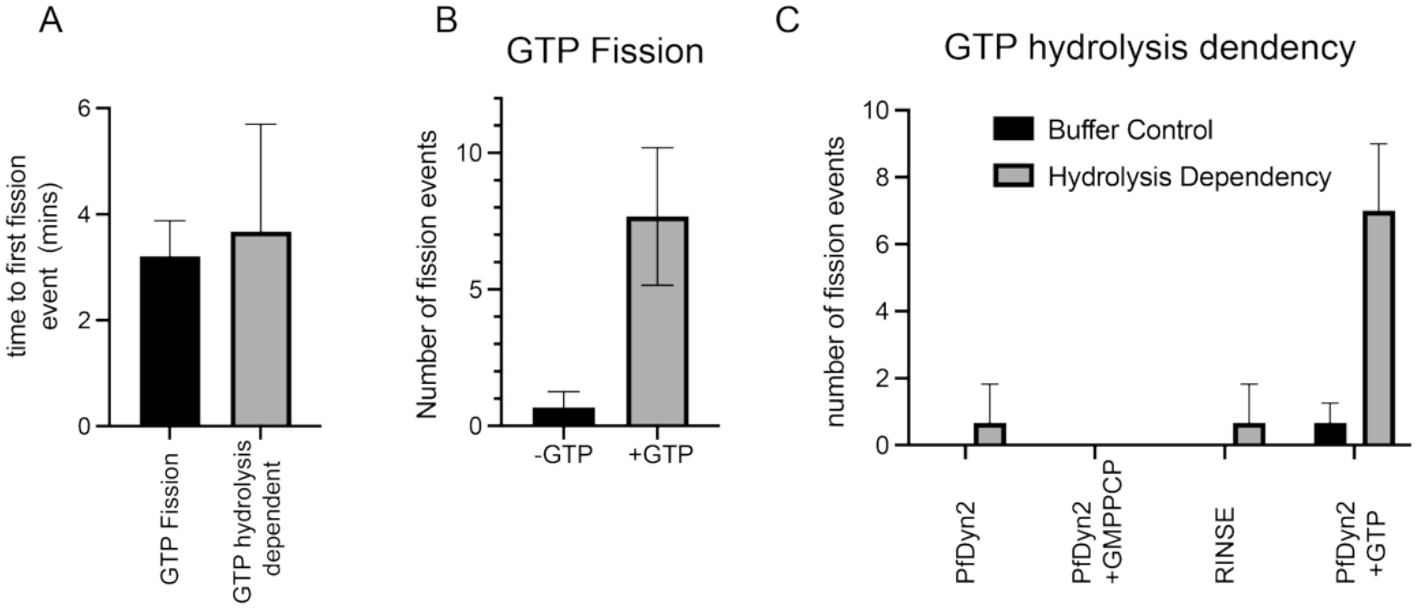
Analysis of fission and hydrolysis dependency fission events on supported membrane tubes. **A.** Quantification of the time from GTP addition to the first fission event in GTP-dependent fission and GTP-hydrolysis dependent fission events within three biological replicates. The error bars are standard deviations. **B**. The number of fission events PfDyn2 WT prior to (-GTP) and after GTP addition (+GTP) in a 4-minute post-GTP addition observation period in GTP-dependent fission assay. The error bars are standard deviations of three biological replicates. **C.** The number of fission events PfDyn2 WT vs buffer control in a 25-minute post-GTP addition observation period in a GTP hydrolysis dependency assay. The error bars are standard deviations of three biological replicates.

**Fig. S10.**
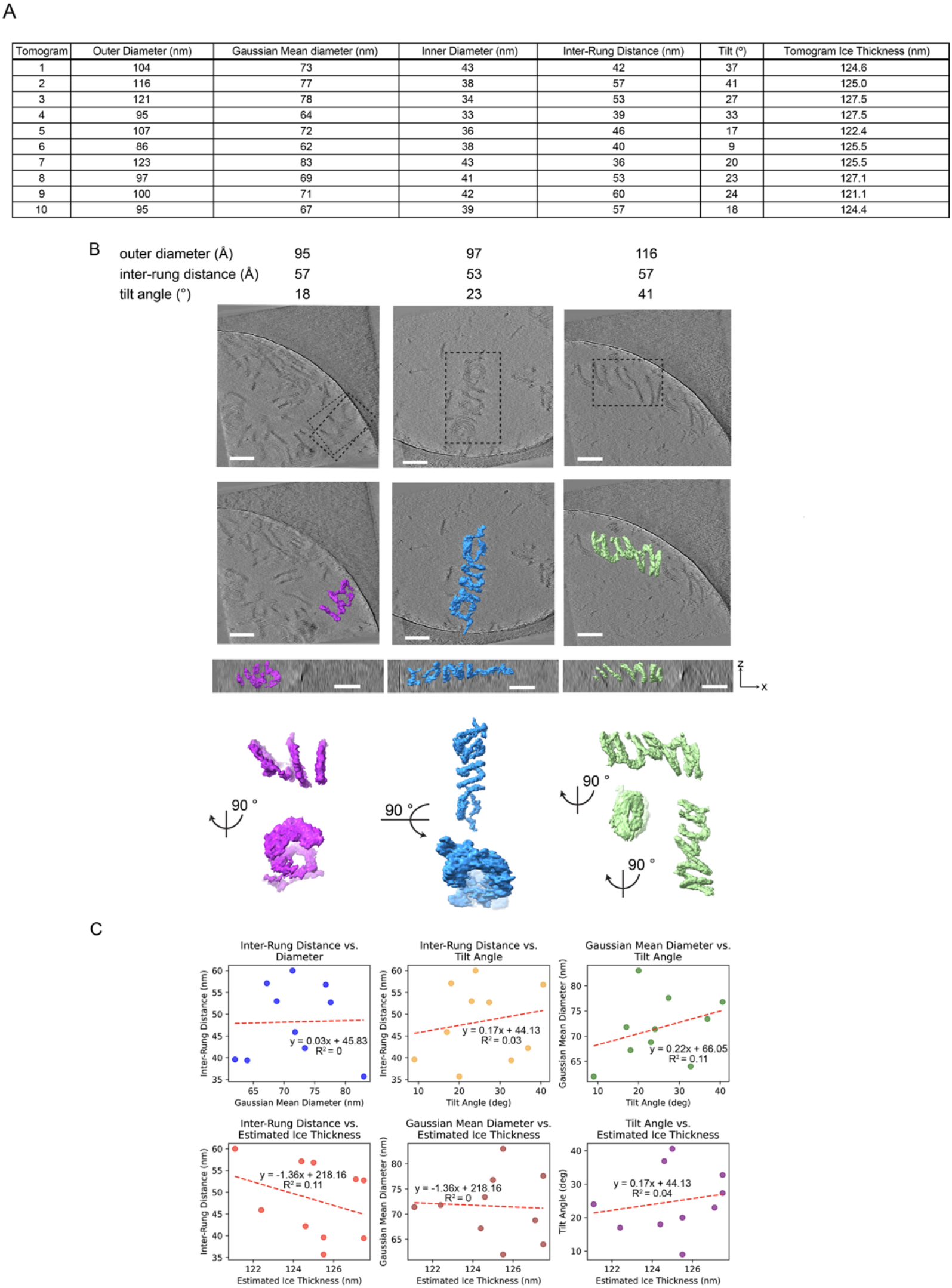
Spiral filament geometric parameter analyses from tomography. **A.** All well-segmented spirals and corresponding spiral parameters: outer diameter, gaussian mean diameter, inner diameter, inter-rung distance and tilt angle along with tomogram ice thickness. **B.** Representative tomogram slice (xy and xz directions) and corresponding spiral parameters. Scale bars are 100 nm. Bottom, Representative Ais segmented spirals where the location is highlighted on the tomograms with a dashed line box (top). **C.** Correlation scatter plots of spiral parameters with corresponding trendlines and correlations.

**Fig. S11.**
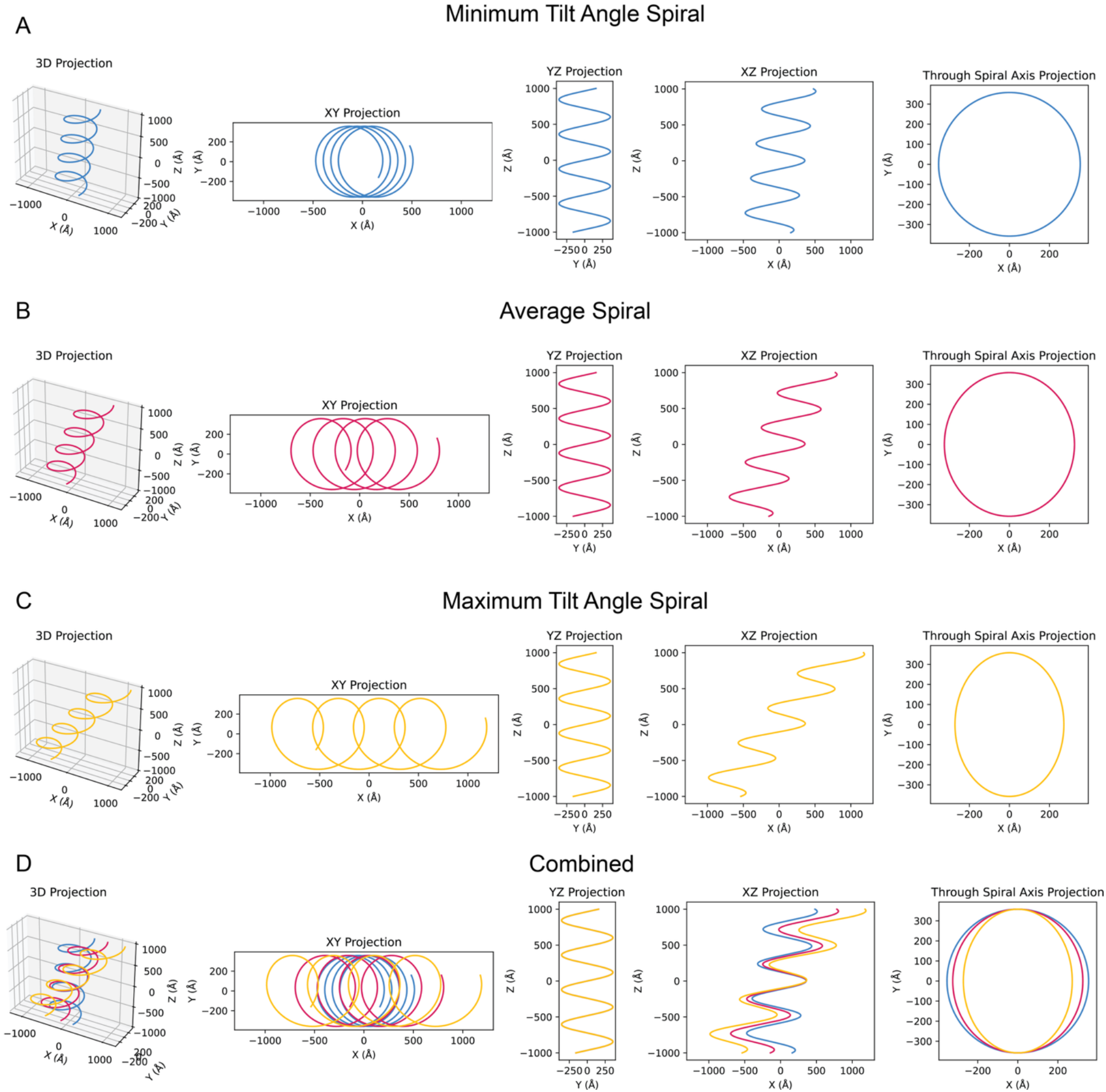
Projections and geometry of the average PfDyn2 spiral filaments at various tilt angles. **A-C.** (left) 3D projection of a spiral calculated from the spiral parameters in Fig. 3C-D. 2D projections of the spiral in the XY (left, middle), YZ (right, middle), and XZ (right). (**A**) minimum tilt angle spiral of 9.0° (**B**) average tilt angle of 24.9° (**C**) maximum tilt angle spiral of 40.6° (**D**) combined A-C projections.

**Fig. S12.**
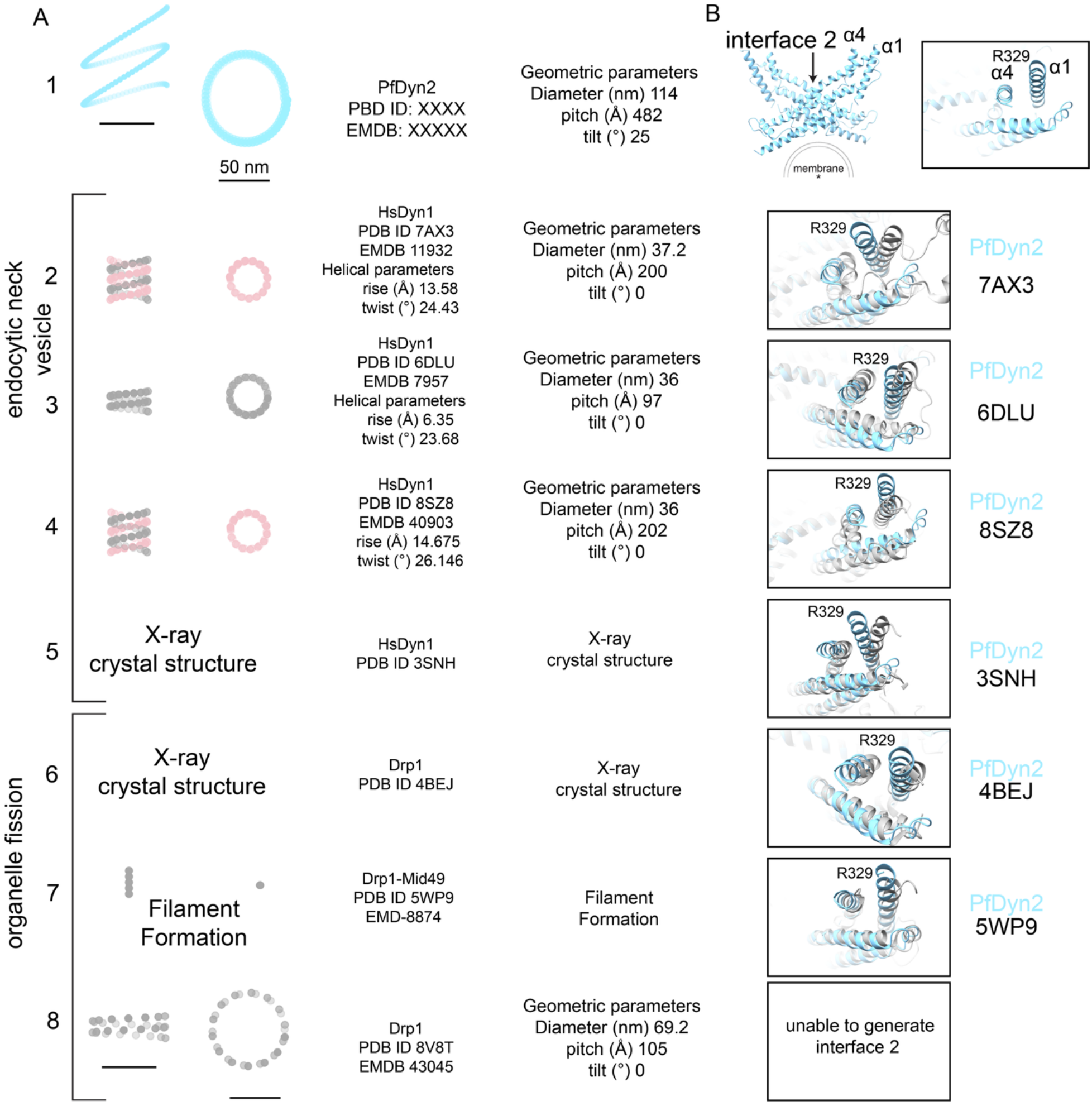
Spiral filament geometric parameters of averaged Cryo-ET PfDyn2 compared to human Drp structures. **A.** 3D volume of averaged geometric parameters derived from cryo-ET data (1); HsDyn1, PDB ID: 7AX3 (2); HsDyn1, PDB ID: 6DLU (3); HsDyn1, PDB ID: 8SZ8 (4); HsDyn1, PDB ID:3SNH, expanded symmetry mates (5); HsDrp1, PDB ID: 4BEJ, expanded symmetry mates (6); HsDrp1-Mid49, PDB ID: 5WP9 (7). Structures 5 and 6, which required expansion of symmetry mates are X-ray crystallography structures, all other comparison structures are derived from cryo-EM. **B.** Cartoon representation and zoom-in of dimer comparisons of PfDyn2 (blue) compared to other Drps (gray) as numbered in panel A.

**Movies S1-3. Movie of PfDyn2 WT Assembly on SMrT and GTP-dependent fission events. Biological replicates 1-3, respectively.**

Timelapse fluorescence imaging of single lipid tubes in SMrT assay. Time shown as MM:SS. Playback, 25 fps (1 frame = 1 s real time). Scale bar, 5 µm.

**Movie S1.** PfDyn2 added at 00:00; GTP added at 04:50.

**Movie S2.** PfDyn2 added at 00:00; GTP added at 04:10.

**Movie S3.** PfDyn2 added at 00:00; GTP added at 03:59.

**Movies S4-6. Movie of PfDyn2 WT Assembly on SMrT and Hydrolysis-dependent fission events. Biological replicates 1-3.**

Timelapse fluorescence imaging of single lipid tubes in SMrT assay. Time shown as MM:SS. Playback, 25 fps (1 frame = 1 s real time). Scale bar, 5 µm.

**Movie S4.** PfDyn2 added at 00:00; GMPPCP added at 04:00; chamber rinse at 08:20; GTP added at 12:20.

**Movie S5.** PfDyn2 added at 00:00; GMPPCP added at 05:57; chamber rinse at 09:40; GTP added at 15:54.

**Movie S6.** PfDyn2 added at 00:00; GMPPCP added at 03:50; chamber rinse at 07:30; GTP added at 11:00.

**Movies S7-13. ArtiaX filtered and averaged tomograms after motion correction, tile stitching and tilt-series alignment were performed.**

**Movies S14-16. Representative chimera generated video of an isolated PfDyn2 spiral segmented and reconstructed from a montaged tilt series.**

**Movie S17. Autodesk Maya generated model of organelle fission dynamin-related protein PfDyn2.**

