## Supplementary figures and images for "Cryo-EM and cryo-ET reveal organelle-scale spiral filaments of a malaria parasite dynamin-related protein for membrane fission"

### fig S1

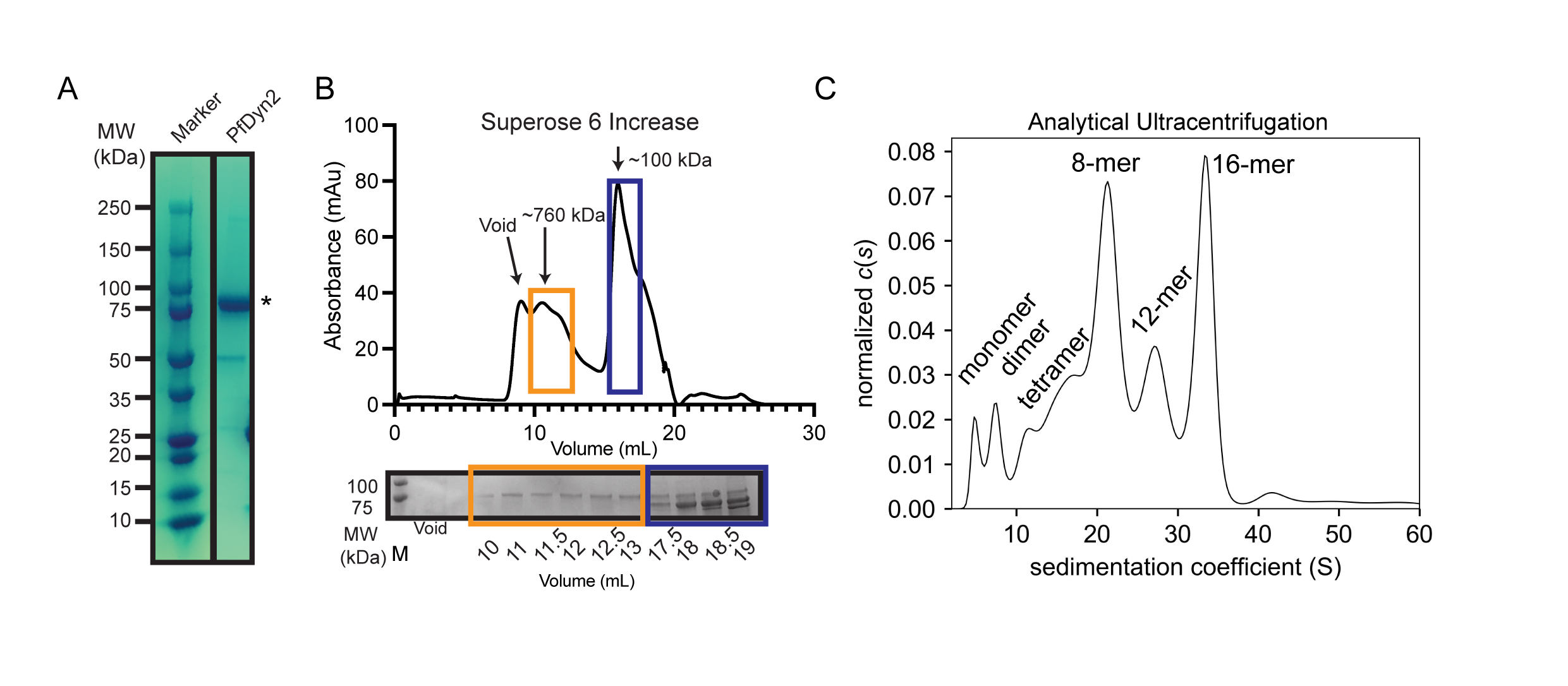

### fig S3

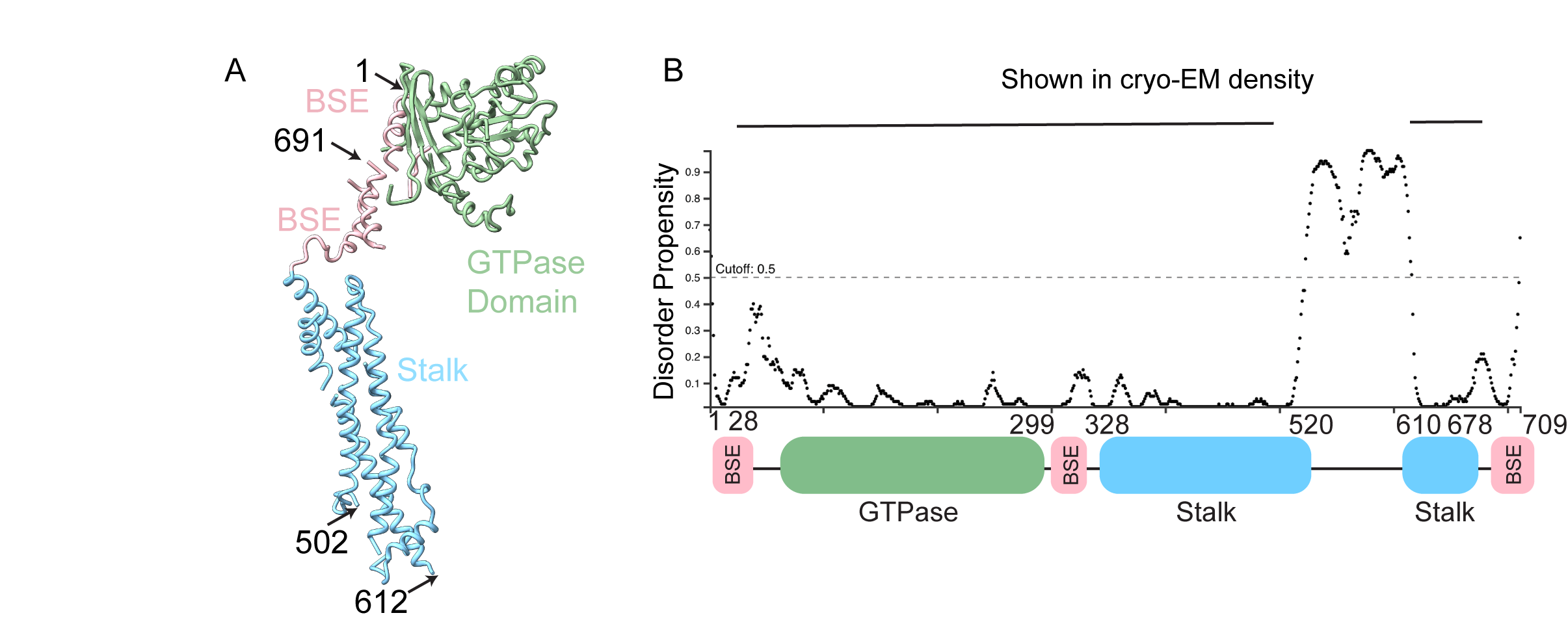

### fig S4

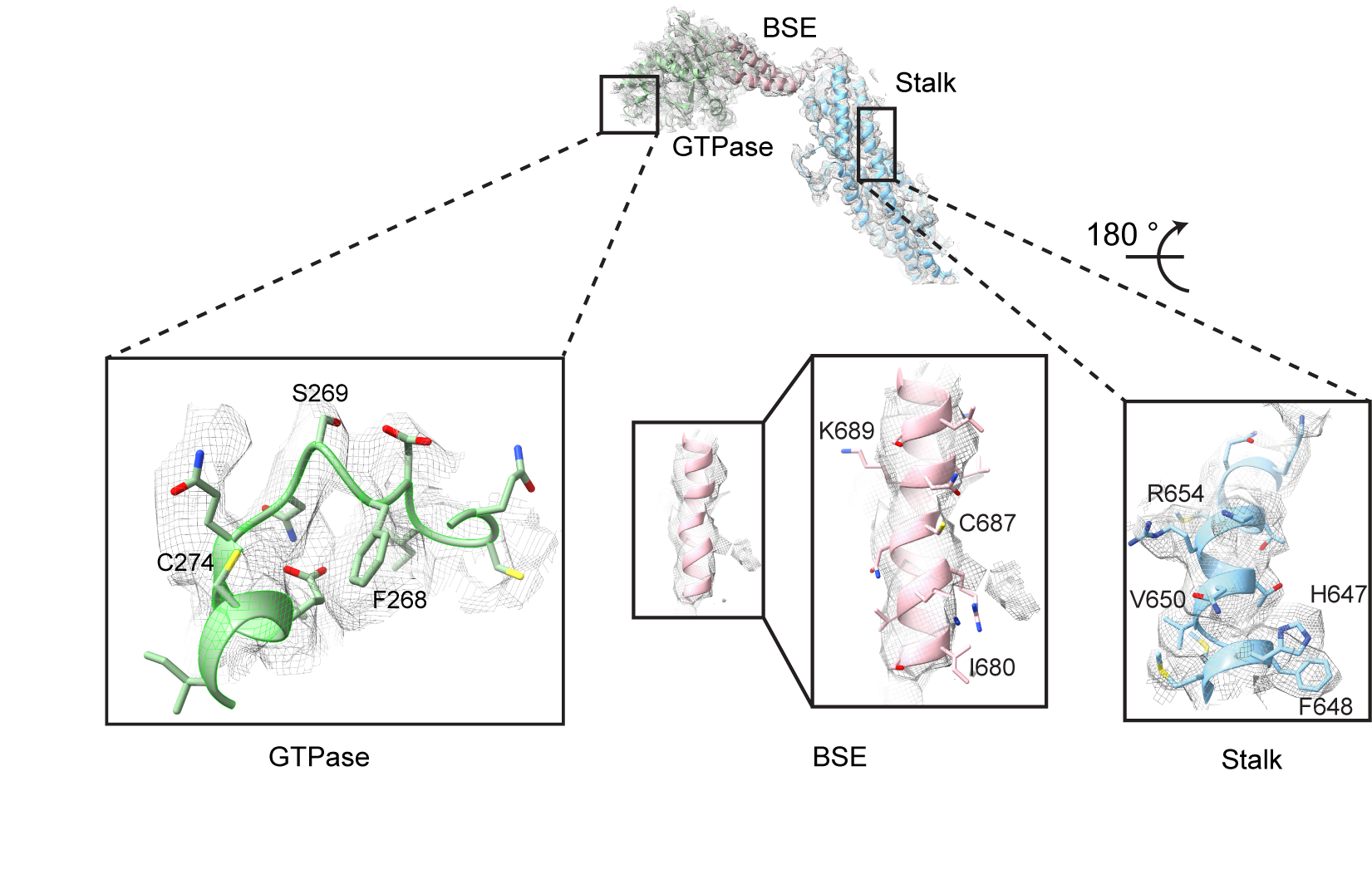

### fig S6

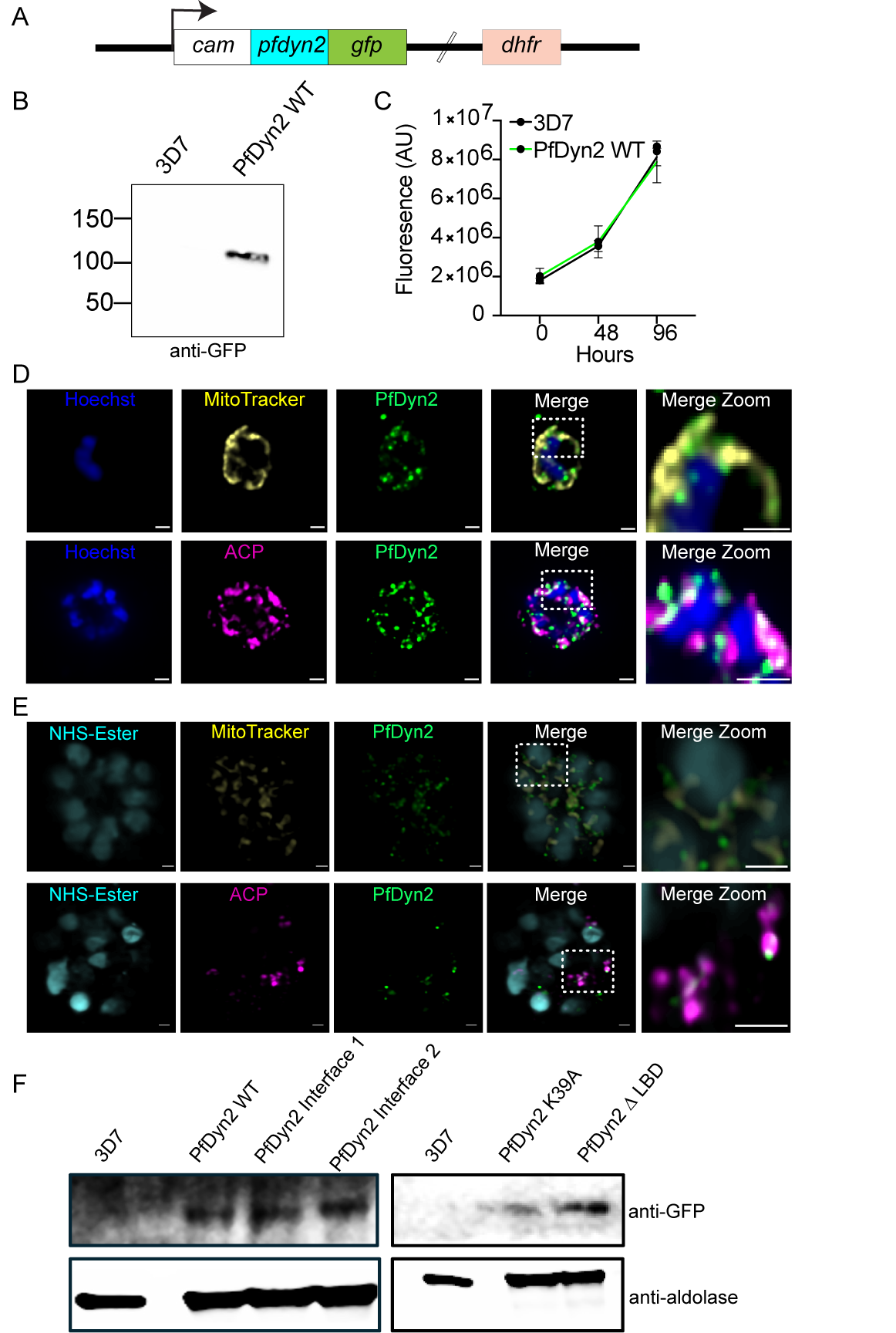

### fig S7

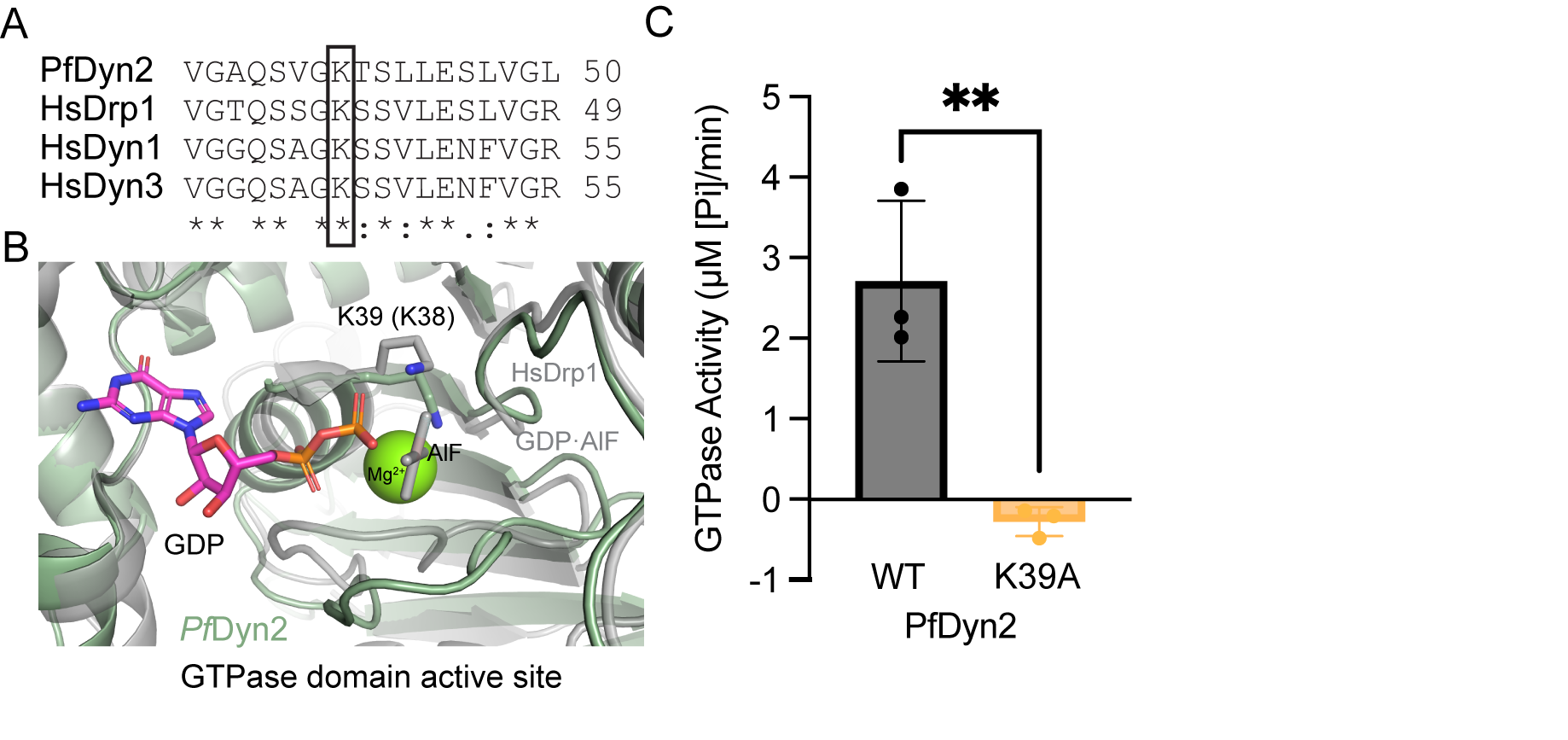

### fig S8

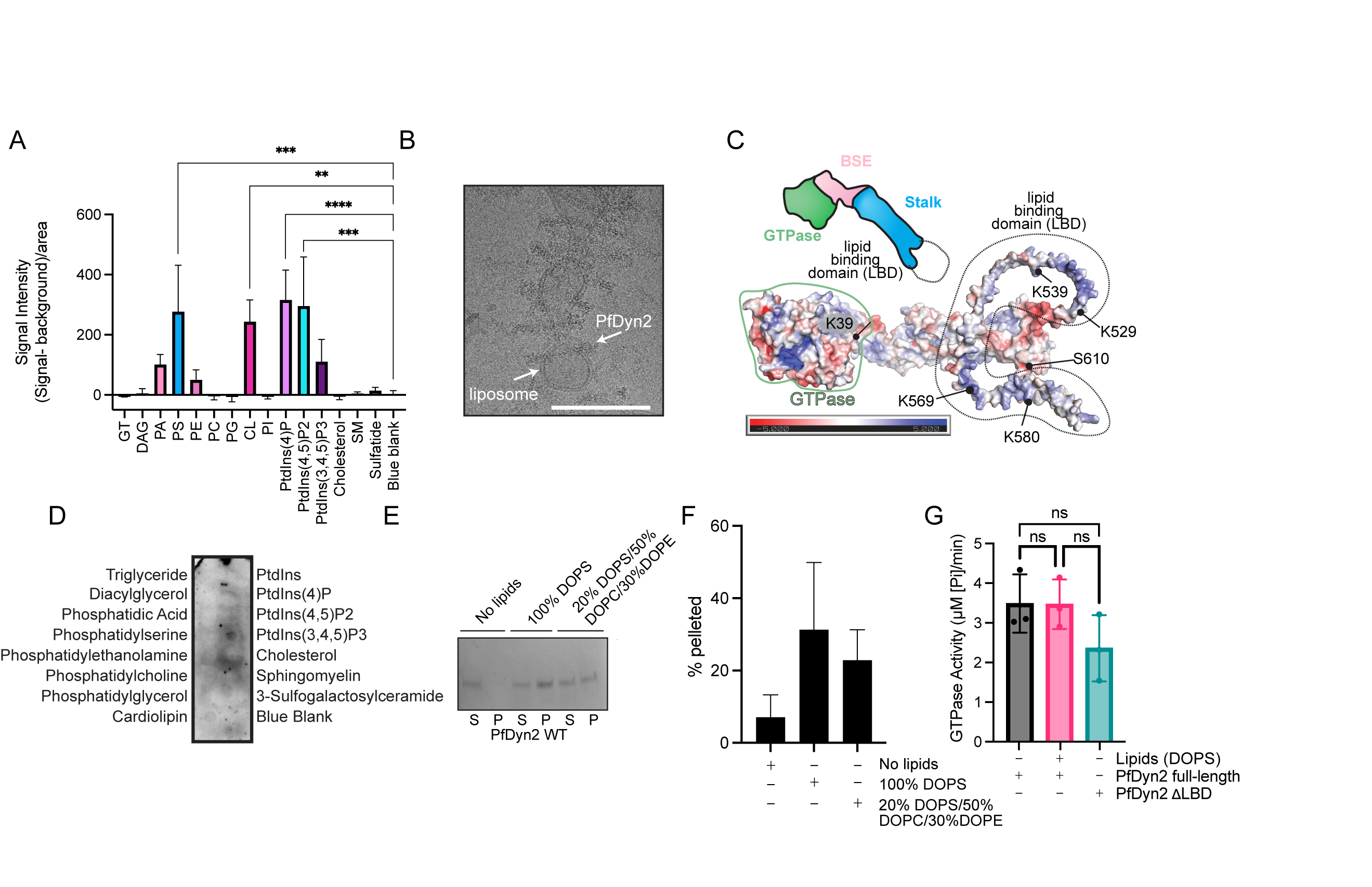

### fig S9

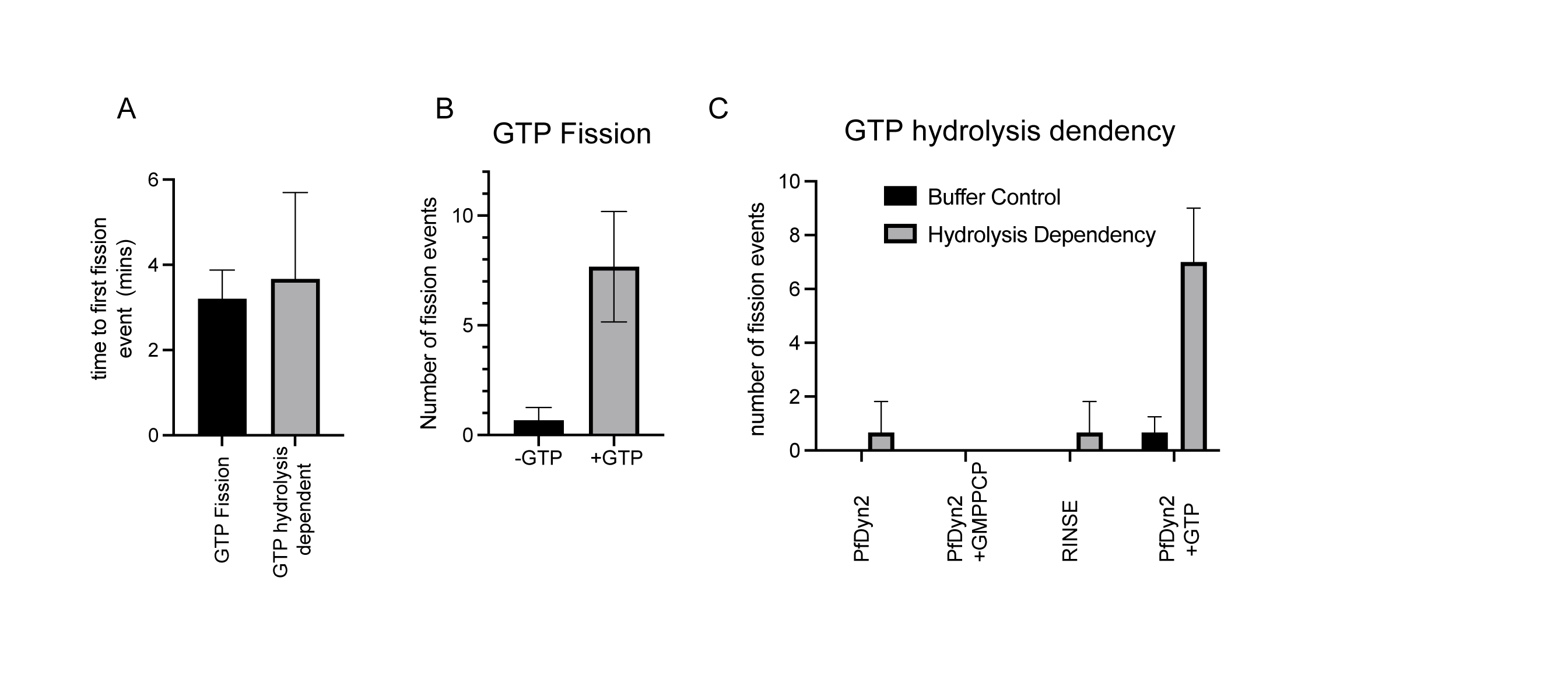

### fig S10

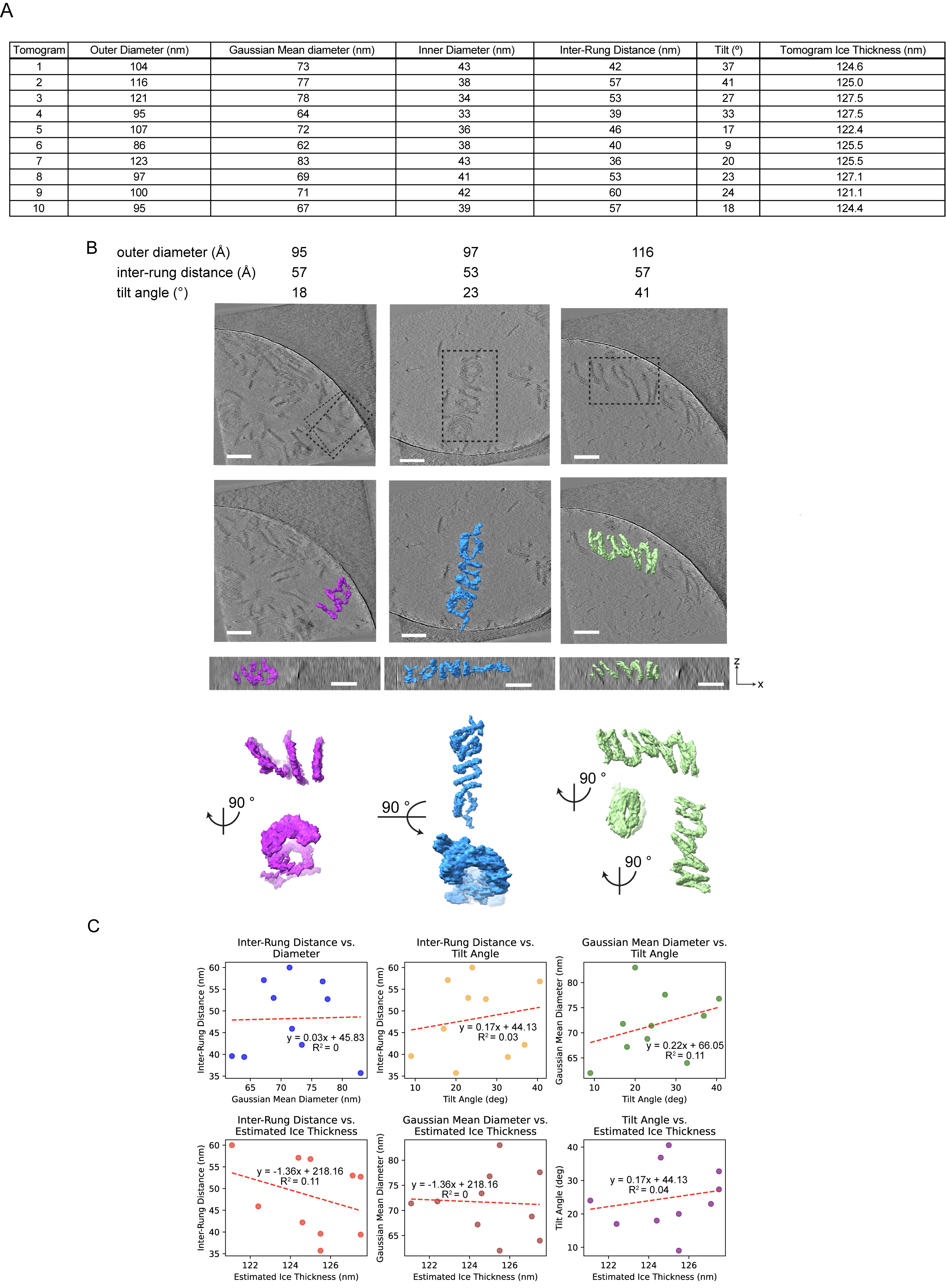

### fig S11

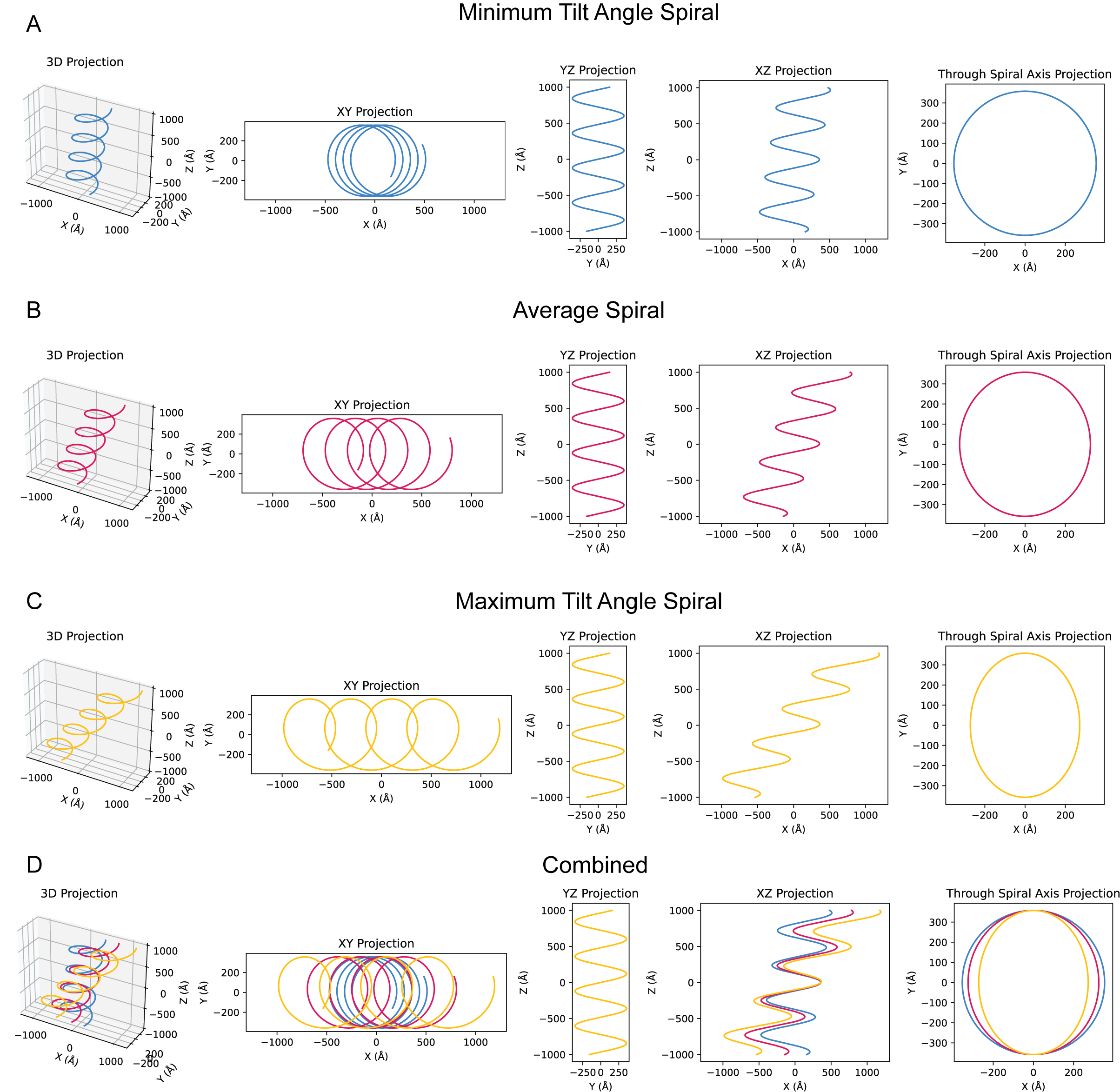

### fig S12

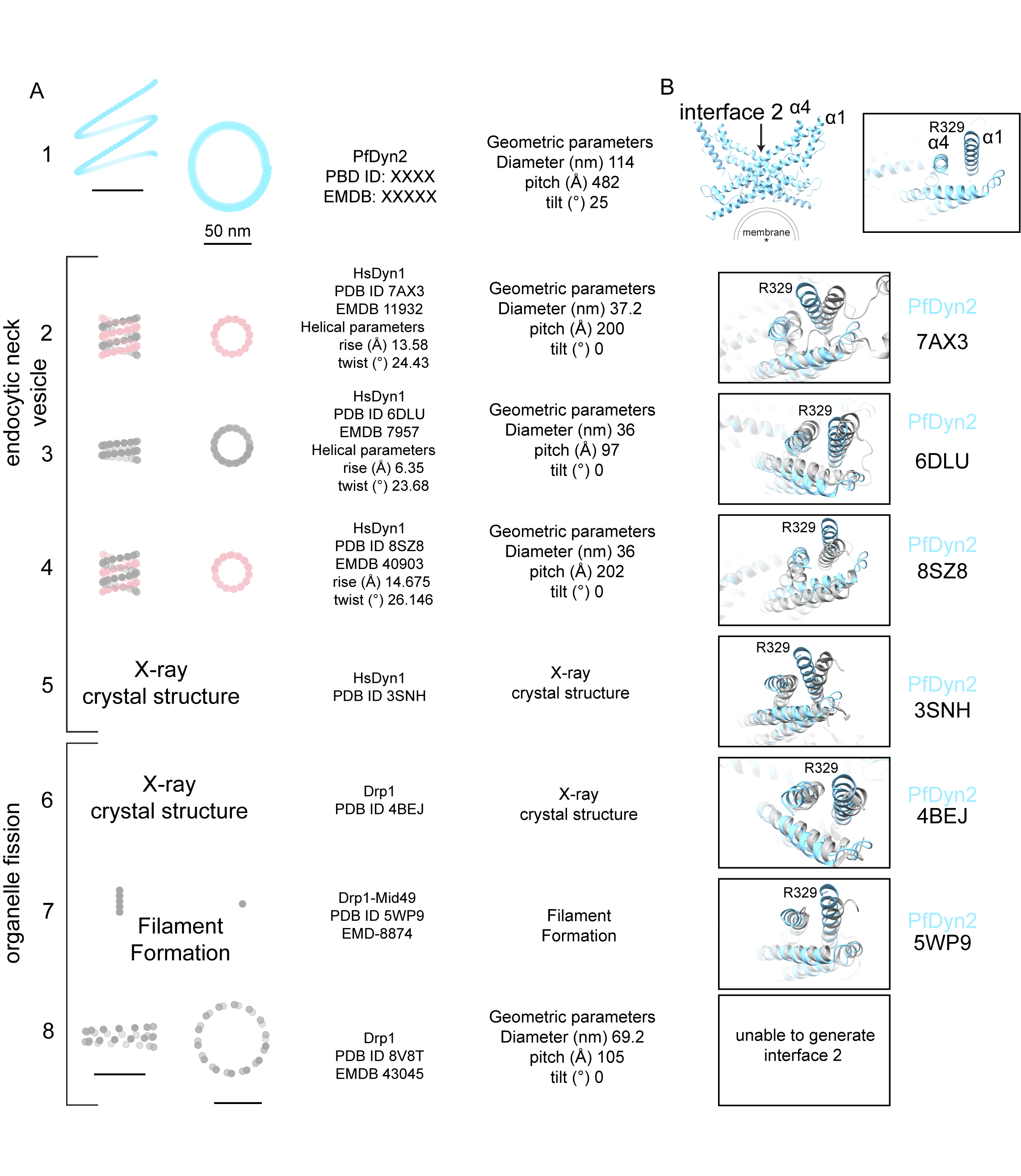

### fig, S2

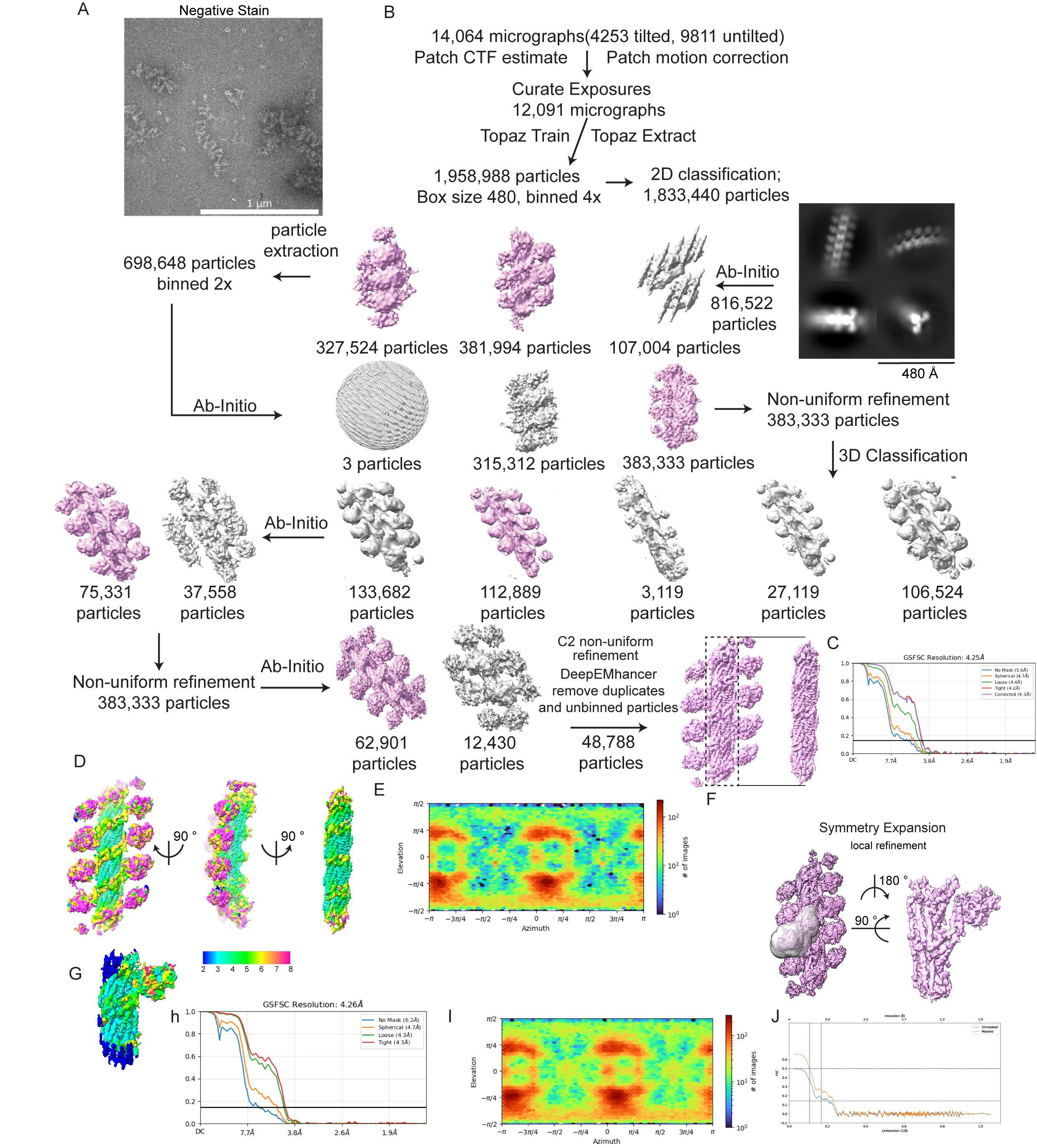

### fig, S5

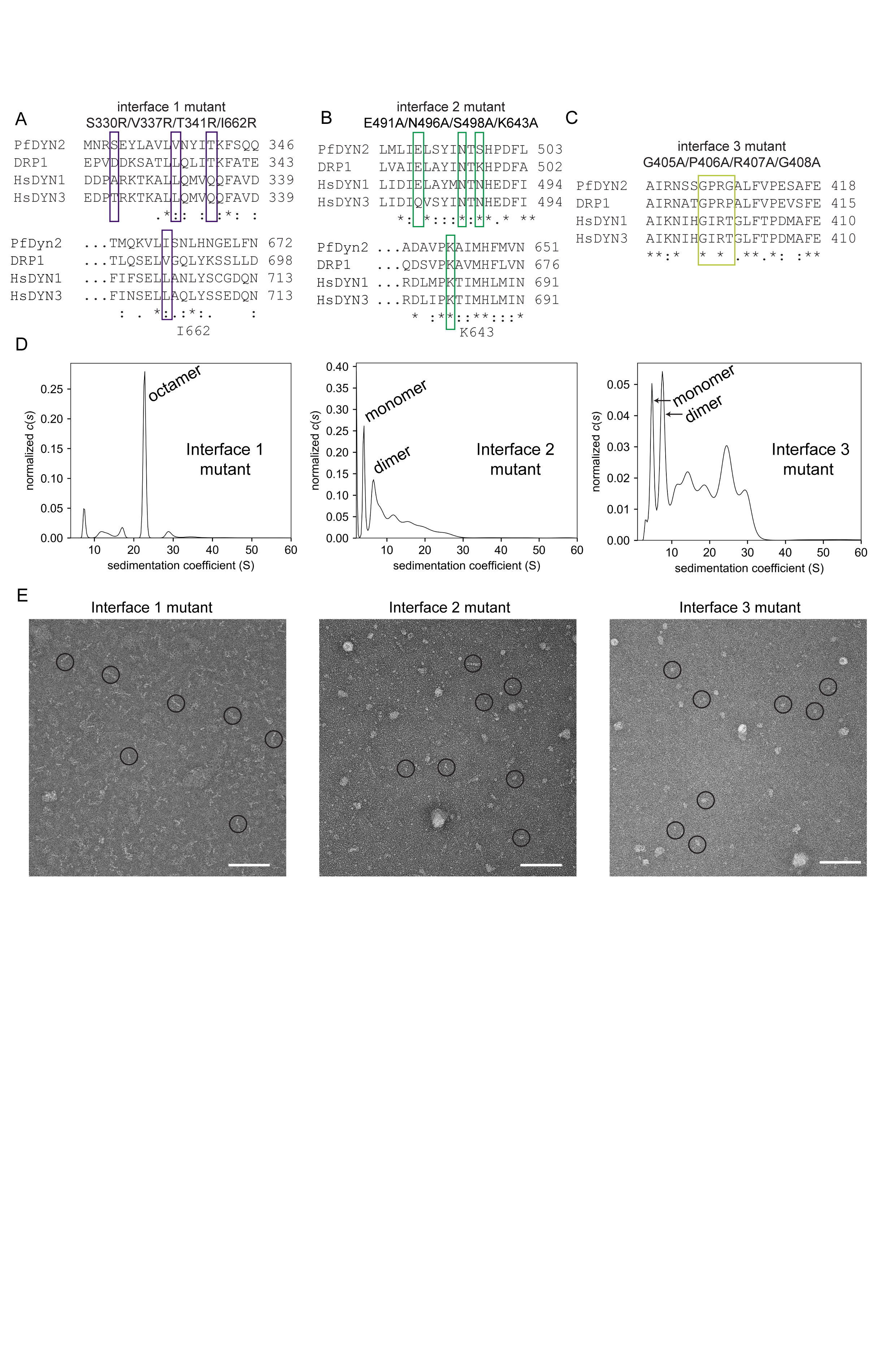
